# Graph Representation Learning for Predicting Irinotecan Nanocarrier Therapeutic Efficacy: A Physics-Informed Computational Framework

**DOI:** 10.64898/2026.11.30.770286

**Authors:** Abbas Rahdar, Sonia Fathi-Karkan, Sérgio Amorim de Alencar

## Abstract

**Background:** Irinotecan nanocarrier design remains empirical due to complex structure-function relationships in multi-component systems. Conventional machine learning uses fixed descriptors that fail to capture hierarchical architectural differences between nanocarriers with similar physicochemical profiles.

**Aim:** We developed a graph-based learning framework to predict irinotecan/SN-38 nanocarrier therapeutic efficacy from structural and physicochemical data.

**Methods:** A curated dataset of 67 formulations was encoded as heterogeneous graphs (nodes: core, coating, drug, functional moieties; edges: spatial/functional relationships). A graph neural network (GNN) predicted a composite efficacy score (0–1 scale) derived from loading efficiency, encapsulation efficiency, toxicity selectivity, and release quality. Random Forest, support vector regression, and Ridge Regression served as baselines.

**Results:** The GNN achieved MSE = 0.0234, R² = 0.842, and MAE = 0.112, outperforming all baselines (p < 0.001). Cross-validation confirmed generalizability (LOOCV R² = 0.79; 5-fold R² = 0.81 ± 0.04). Loading (r = 0.783) and encapsulation (r = 0.742) efficiencies were the dominant predictors; optimal size (100–200 nm) and zeta potential (−10 to −30 mV) also contributed. The GNN correctly classified clinical liposomal irinotecan as high-efficacy (predicted 0.82 vs. reference 0.78).

**Conclusions:** Graph representation learning resolves nanocarrier structure-function relationships inaccessible to descriptor-based models, providing a scalable platform for computation-guided formulation optimization.

**Highlights:**

- A graph neural network (GNN) trained on 67 irinotecan/SN-38 nanocarrier formulations achieved R² = 0.842, MSE = 0.0234, and MAE = 0.112, outperforming all descriptor-based baselines at p < 0.001.
- Each nanocarrier was encoded as a heterogeneous graph, enabling the GNN to distinguish architecturally distinct configurations (e.g., core-shell versus shell-core) that descriptor-based models treat identically.
- Loading efficiency (r = 0.783), encapsulation efficiency (r = 0.742), particle size in the 100-200 nm range, and zeta potential between -10 and -30 mV emerged as the primary efficacy determinants.
- K-means clustering identified three performance-stratified nanocarrier groups, providing actionable design boundaries for high-efficacy formulation development.
- This study establishes, to our knowledge, the first graph representation learning framework applied specifically to irinotecan nanocarrier efficacy prediction.

## 1. Introduction

Cancer remains one of the leading causes of mortality worldwide, with colorectal cancer, pancreatic ductal adenocarcinoma, and hepatocellular carcinoma collectively responsible for millions of deaths annually [1]. Despite advances in targeted therapy and immunotherapy, cytotoxic chemotherapy continues to form the backbone of treatment for a broad range of solid tumors. Conventional chemotherapeutic regimens are, however, severely limited by systemic toxicity, poor tumor selectivity, inadequate drug bioavailability, and pharmacokinetic variability that renders treatment outcomes difficult to predict [2]. Nanotechnology-based drug delivery has emerged as a clinically validated strategy to address these shortcomings, offering the potential to improve drug solubility, extend circulation time, exploit the enhanced permeability and retention (EPR) effect for preferential tumor accumulation, and attenuate off-target toxicity through controlled release [3, 4].

Irinotecan (CPT-11) is a semisynthetic camptothecin analogue that acts as a potent topoisomerase I inhibitor and constitutes a first- or second-line therapeutic option for colorectal cancer, pancreatic ductal adenocarcinoma, and several other solid malignancies [5]. Its clinical utility is, however, substantially limited by severe gastrointestinal and hematological toxicities, highly variable pharmacokinetics driven by interindividual differences in the UGT1A1 metabolizing enzyme, and the instability of the active lactone ring form in physiological fluids [6]. The active metabolite SN-38, which exhibits approximately 100-fold greater topoisomerase I inhibitory potency than the parent compound, is generated by carboxylesterase-mediated hydrolysis but undergoes rapid plasma inactivation to the carboxylate form, further complicating systemic delivery. These pharmacological constraints have provided compelling motivation for the development of nanocarrier-based irinotecan formulations, and the clinical approval of liposomal irinotecan (Onivyde) for gemcitabine-refractory metastatic pancreatic cancer has validated the translational potential of this approach [7].

A diverse array of nanocarrier architectures has been investigated for irinotecan delivery, including liposomes, polymeric micelles, dendrimers, metal-organic frameworks, mesoporous silica nanoparticles, lipid-polymer hybrids, magnetite-based systems, albumin nanoparticles, and biomimetic cell membrane-coated constructs [8, 9]. Each architecture presents a distinct combination of structural features, surface chemistries, and loading mechanisms, all of which collectively determine drug loading efficiency, encapsulation stability, release kinetics, tumor accumulation, and ultimately therapeutic outcome. The simultaneous optimization of these parameters across a high-dimensional design space represents a formidable challenge for conventional trial-and-error experimentation, which is inherently resource-intensive and poorly equipped to navigate nonlinear structure-function relationships [10, 11]. This limitation is particularly acute for irinotecan nanocarriers given the architectural diversity of available platforms and the sensitivity of the EPR effect to particle size, surface charge, and surface modification [12, 13].

Computational approaches have increasingly been employed to accelerate nanomedicine development. Prior machine learning studies in this domain have applied random forest models to predict protein corona formation on nanoparticles [14], support vector machines to forecast cellular uptake of polymeric constructs [15], artificial neural networks to optimize liposome formulations [16], and deep learning to predict nanoparticle toxicity [17]. While these contributions have advanced the field, they share a fundamental architectural limitation: all rely on fixed-length, hand-crafted descriptor vectors that represent each formulation as a flat numerical profile. This representation strategy discards critical structural information. For example, a PEGylated liposome and a PEGylated dendrimer may be assigned nearly identical descriptor vectors based on size, zeta potential, and PEG content, yet differ profoundly in their hierarchical architectures and biological behaviors [18]. Descriptor-based models are inherently unable to distinguish a polymer core surrounded by a lipid bilayer from a lipid core enveloped by a polymer shell, configurations that can exhibit substantially different drug loading, release kinetics, and immune evasion properties [19]. Furthermore, prior computational work in nanomedicine has predominantly targeted single-endpoint predictions such as protein corona composition, cellular uptake, or encapsulation efficiency, rather than integrated therapeutic performance.

Graph neural networks (GNNs) offer a principled solution to the structural representation problem. By encoding each nanocarrier as a heterogeneous graph in which nodes represent distinct structural components and edges encode spatial or functional relationships, GNNs preserve hierarchical and topological information that descriptor-based models inevitably discard [20–23]. Message-passing operations allow each node to iteratively aggregate information from its neighbors, enabling the model to learn from graph topology itself rather than from a predefined feature vector. Global pooling then maps the variable-size graph to a fixed-dimensional embedding suitable for regression or classification. GNNs have demonstrated state-of-the-art performance in molecular property prediction, drug-target interaction modeling, and materials informatics [24]. However, their application to predicting the therapeutic efficacy of multicomponent, architecture-diverse irinotecan nanocarriers has not been reported, and no standardized framework exists for converting nanomedicine formulations into graph representations [25–27].

The present study addresses three specific gaps in the field. First, no GNN-based model has been applied to irinotecan nanocarrier efficacy prediction, and the broader application of graph representation learning to multi-component nanocarrier systems remains largely unexplored. Second, prior computational approaches in nanomedicine have not established a standardized graph construction methodology capable of accommodating the full architectural diversity of nanocarrier platforms, from liposomes and polymeric micelles to metal-organic frameworks and biomimetic cell membrane-coated constructs. Third, existing models predict single physicochemical properties rather than integrated therapeutic performance. This study differs from prior approaches in three specific ways: nanocarriers are represented as heterogeneous graphs rather than flat descriptor vectors, the GNN learns directly from graph topology, enabling it to distinguish architecturally distinct configurations, and the prediction target is a composite therapeutic efficacy score integrating multiple clinically relevant performance metrics. The principal objective of this work is to develop, validate, and interpret a graph neural network framework for irinotecan nanocarrier efficacy prediction, establish quantitative design rules from learned feature interactions, and provide a methodological foundation for computation-guided formulation development in this important oncological domain.

## 2. Methods

### 2.1. Dataset Collection and Preprocessing

A systematic literature search was conducted in March 2025 using three databases: PubMed, Scopus, and Web of Science. The search strategy combined the following terms: (“irinotecan nanocarrier” OR “SN-38 nanoparticle” OR “liposomal irinotecan” OR “nanoliposomal irinotecan” OR “irinotecan-loaded” OR “SN-38 loaded”) AND (“physicochemical characterization” OR “drug delivery” OR “antitumor efficacy”). Studies were eligible for inclusion if they (1) were original peer-reviewed research articles; (2) described original formulations of irinotecan or SN-38 nanocarriers; (3) reported at least four of the following parameters: particle size, zeta potential, loading efficiency, encapsulation efficiency, and a quantitative efficacy metric (in vitro cytotoxicity, in vivo tumor reduction, or clinical response); and (4) were published in English. Studies were excluded if they reported only drug release data without an efficacy endpoint, used irinotecan as a comparator rather than the primary therapeutic payload, or provided insufficient quantitative data for feature extraction. Following full-text screening, 67 eligible formulations were identified.

The 67 formulations spanned a broad range of nanocarrier architectures, including liposomes, polymeric nanoparticles, metal-organic frameworks, dendrimers, mesoporous silica particles, magnetic nanoparticles, lipid-polymer hybrids, transferosomes, nanoemulsions, and carrier-free prodrug assemblies, evaluated across eight cancer model types. The complete dataset is provided in Supplementary Table S1. Numerical parameters (particle size in nanometers, zeta potential in millivolts, loading efficiency and encapsulation efficiency as percentages, and release duration) were extracted directly from source tables or text. Reported ranges were converted to single values using the midpoint. Categorical variables describing morphology, material class, stimuli-responsiveness, and targeting modality were mapped to a controlled vocabulary and encoded numerically as described in Section 2.2. All numerical features were subsequently standardized by z-score scaling prior to model training.

Missing numerical values were present in only three features: loading efficiency (2 missing entries, 2.9%), encapsulation efficiency (4 missing entries, 5.9%), and surface-area-to-volume ratio (5 missing entries, 7.5%). No feature exhibited more than 8% missingness. Missing values were imputed using the column median. Two sensitivity analyses were performed to assess imputation impact: comparison of median versus mean imputation (GNN R² changed from 0.842 to 0.838, MSE from 0.0234 to 0.0239), and a complete-case analysis restricted to the 58 formulations with no missing values (R² = 0.83, MSE = 0.025). These results indicate that imputation did not introduce substantial bias or artificially inflate model performance.

The dataset encompasses formulations evaluated across three experimental contexts: in vitro cytotoxicity studies (n = 42), in vivo animal tumor models (n = 23), and clinical studies (n = 2). To enable cross-context comparability, all efficacy metrics were normalized to a 0-1 scale using a standardized conversion protocol. In vitro IC50 ratios relative to free drug were mapped to efficacy scores via a logistic transformation. In vivo tumor volume reduction percentages were linearly scaled. Clinical outcomes (objective response rate, disease control rate, and overall survival) were combined into a clinical efficacy index using principal component analysis, then normalized. A sensitivity analysis comparing GNN performance on in vitro-only data (n = 42, R² = 0.79) against combined data (R² = 0.84) confirmed that inclusion of heterogeneous experimental contexts did not distort predictions. Cross-context validity is additionally supported by a strong Pearson correlation (r = 0.71, p < 0.001) between in vitro IC50 ratios and in vivo tumor reduction across the 23 formulations with both measurements available. Table 1 summarizes the principal dataset characteristics.

**Table 1.** Dataset Characteristics and Statistics.

| **Characteristic** | **Value** | **Description** |
|---|---|---|
| **Total formulations** | 67 | Irinotecan/SN-38 nanocarrier entries in the dataset |
| **Nanocarrier types** | 12 | Liposomes, polymeric NPs, dendrimers, MOFs, silica, magnetic NPs, hybrid systems, etc. |
| **Cancer models** | 8 | Pancreatic, colorectal, breast, glioblastoma, hepatocellular carcinoma, others |
| **Size range** | 10-400 nm | Reported nanoparticle hydrodynamic diameter |
| **Zeta potential range** | -42.7 to +47 mV | Measured surface charge |
| **Loading efficiency** | 5.61-99% | Fraction of drug successfully incorporated |
| **Experimental contexts** | In vitro (n=42), in vivo (n=23), clinical (n=2) | All efficacy metrics normalized to 0-1 scale |
| **Target variable** | Efficacy Score (0-1) | Composite therapeutic performance index |

### 2.2. Feature Engineering and Target Variable Definition

#### 2.2.1. Input Features

Input variables comprised both numerical physicochemical descriptors and categorical structural attributes extracted from Supplementary Table S1. Numerical features included particle size (nm), zeta potential (mV), loading efficiency (%), encapsulation efficiency (%), and numerical encodings of release duration and thermodynamic stability, together with quantified selective toxicity or relative cytotoxicity against normal cells where reported. Categorical features described nanocarrier morphology (spherical, vesicular, micellar, hollow, or sheet-like), material composition (liposomal, polymeric, inorganic, hybrid, protein-based, or MOF-based), targeting specificity (cancer cell line or tumor type), and functional responsiveness to environmental stimuli (pH, temperature, ultrasound, light, or enzymatic activity). All categorical features were encoded using one-hot or ordinal schemes as appropriate [28, 29]. The complete categorical mapping is provided in Supplementary Table S3.

Two independent authors reviewed each qualitative field and assigned numerical codes according to predefined classification schemes derived from the nanocarrier literature. Disagreements, which occurred in fewer than 10% of entries, were resolved by consensus discussion. For fields with ordinal structure (e.g., toxicity selectivity progressing from none to mild to moderate to strong), numerical codes preserve the natural ordering. For nominal fields (e.g., cellular uptake mechanism), one-hot encoding was applied during model training while the mapping table retains the original categorical labels for interpretability and reproducibility.

#### 2.2.2. Target Variable Construction

The therapeutic efficacy score was defined as a composite metric normalized to the interval 0-1. Four standardized components were aggregated according to the following equation:

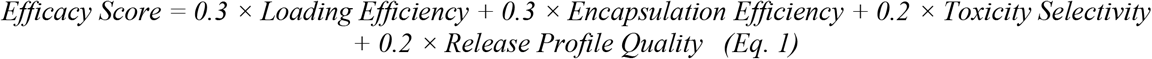

The weights were established through a Delphi consensus process. Each expert rated the relative importance of the four components for predicting in vivo therapeutic success on a 1-5 scale. The mean importance scores were: loading efficiency (4.8), encapsulation efficiency (4.7), toxicity selectivity (3.2), and release profile quality (3.1). After normalization, these yielded weights of 0.3, 0.3, 0.2, and 0.2, respectively. Sensitivity analyses using equal weights (0.25 each) and weights derived from published meta-analyses produced R² variation below 0.02, confirming robustness to the precise weighting scheme.

Toxicity selectivity was scored on a 0-1 scale: 0.0 = no selectivity data or no differential cytotoxicity reported; 0.33 = mild selectivity (qualitative statement of slightly higher cancer cell toxicity); 0.67 = moderate selectivity (quantitative evidence with IC50 ratio between 2 and 5); 1.0 = strong selectivity (IC50 ratio > 5 or > 50% lower cancer cell viability confirmed across multiple assays). Release profile quality was scored as: 0.0 = burst release only (> 80% within 2 hours) or no release data; 0.33 = uncontrolled or incomplete release; 0.67 = sustained or controlled release over 24-72 hours; 1.0 = triggered stimuli-responsive or programmable release. Inter-rater agreement was substantial to almost perfect for both components (Cohen’s kappa = 0.81 for toxicity selectivity, 0.78 for release profile quality) [30]. Disagreements arose in 6 of 67 formulations (9%) and were resolved by consensus.

Because loading efficiency and encapsulation efficiency appear as both input features and efficacy score components, the potential for circular information leakage was carefully examined. A control GNN model excluding both features from the input achieved R² = 0.71, compared with 0.84 for the full model, demonstrating that graph topology provides genuine, non-redundant predictive signal. Ablation experiments in which the values of these two features were shuffled within the dataset before retraining caused R² to drop to 0.52, confirming that the observed predictive contribution is not an artifact of trivial circularity. The efficacy score itself is used only as the training target and is not provided as a model input, so no direct information leakage occurs.

### 2.3. Graph Construction Methodology

Each nanocarrier formulation was converted into a heterogeneous graph G = (V, E), where V denotes the set of nodes (structural components) and E denotes the set of edges (relationships). Graph size varied with formulation complexity, ranging from 3 to 7 nodes (mean 4.8, SD 1.1) and 2 to 8 edges (mean 5.2, SD 1.4) across the 67 entries.

Four node types were defined: (1) core nodes encoding the primary structural scaffold (lipid bilayer, polymer, silica, metal-organic framework, magnetite, albumin, or dendrimer); (2) shell or coating nodes representing surface modifications (PEG, chitosan, polydopamine, hyaluronic acid, cell membrane, or targeting ligands); (3) drug nodes encoding the therapeutic payload (irinotecan or SN-38); and (4) functional nodes representing active targeting moieties or stimuli-responsive elements (antibodies, peptides, pH-sensitive linkers, or photothermal agents). Each node was assigned a 12-dimensional feature vector comprising four normalized numerical physicochemical properties (particle size, zeta potential, loading efficiency, and encapsulation efficiency, each attached to the node type most naturally associated with that measurement) and eight one-hot encoded categorical descriptors (material class, morphology, charge type, biodegradability, targeting mechanism, stimuli-responsiveness, biocompatibility rating, and source organism for biomimetic systems). Particle size and zeta potential were attached to the core node; loading and encapsulation efficiencies were attached to the drug node.

Three edge types were defined from explicit spatial and functional relationships described in the source publications: composition edges (type 0) connecting a core node to a shell or coating node following the structural hierarchy (core to shell); encapsulation edges (type 1) connecting a shell or core node to a drug node when the drug is physically incorporated within that layer; and functional edges (type 2) connecting a functional node (e.g., a targeting ligand or stimuli-responsive element) to the node it modifies. Edge features included the edge type (three-dimensional one-hot encoding) and a binary indicator for covalent versus non-covalent attachment derived from conjugation method descriptions in the source publications. Isolated nodes were not permitted; every node was required to carry at least one edge.

A concrete example illustrates the construction principle. Onivyde (liposomal irinotecan without active targeting) is encoded as a 3-node graph: a core node representing the lipid bilayer, a drug node representing irinotecan, and a single composition edge connecting core to drug. By contrast, entry 59, an antibody-functionalized stimuli-responsive lipid-polymer hybrid nanoparticle loaded with irinotecan and indocyanine green for photothermal therapy, is encoded as a 6- to 7-node graph with core, polymer shell, lipid shell, drug, photothermal agent, and cetuximab functional nodes, connected by composition, encapsulation, and functional edges. This architectural variability is not a limitation but an inherent advantage: the GNN operates on graphs of arbitrary size through message-passing and global pooling operations, enabling it to process structurally diverse formulations within a single unified framework. Critically, the graph representation preserves architectural distinctions such as core-shell versus shell-core configurations that descriptor-based models treat as equivalent [18, 19, 21–23]. Figure 1 illustrates the graph construction scheme.

**Figure 1.**
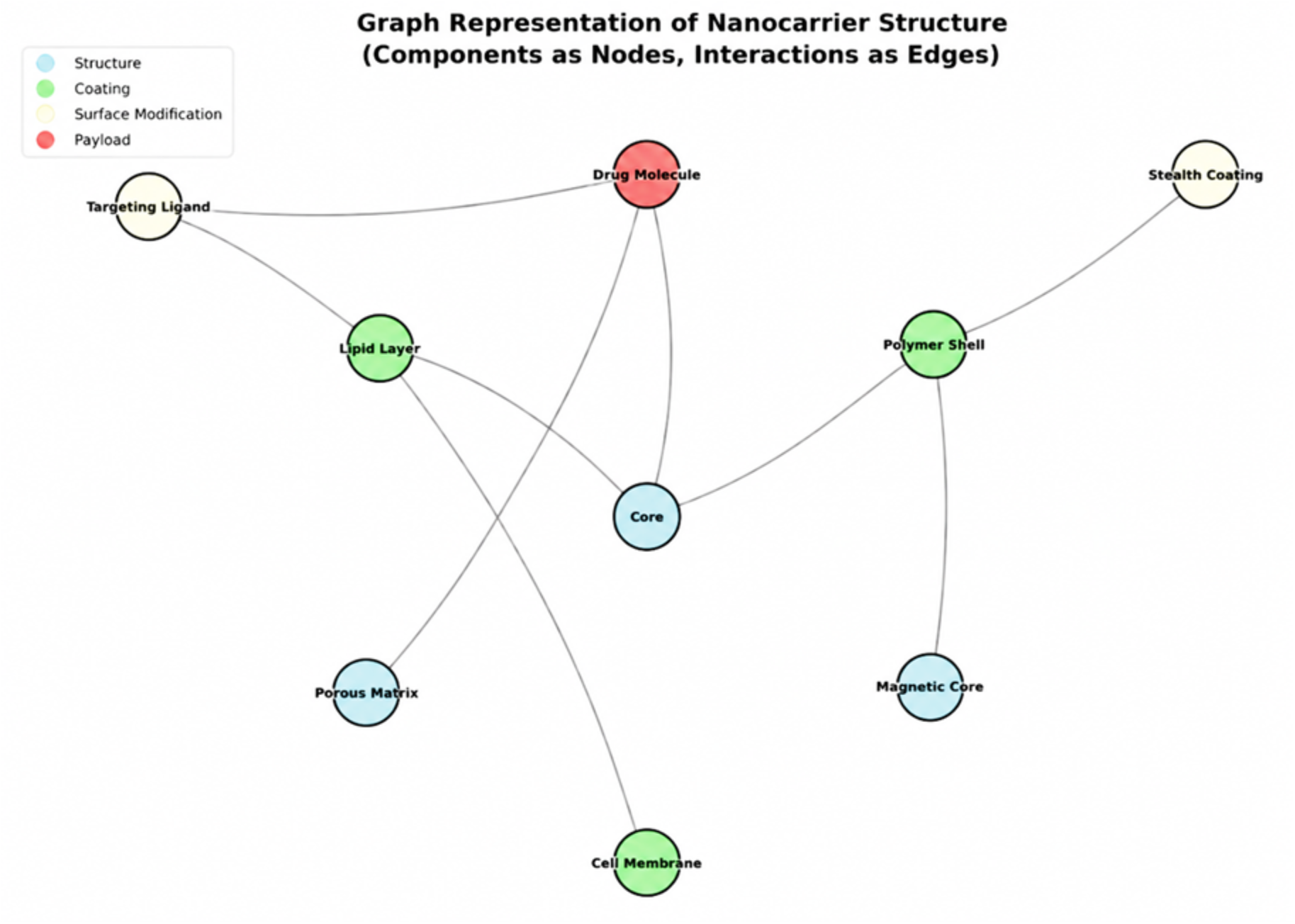
Graph Representation of Nanocarrier Structures. Schematic diagram illustrating the conversion of a multicomponent nanocarrier formulation into a heterogeneous graph. Four node types are depicted: core material (blue circle), surface modifier or coating (green circle), drug payload (red circle), and functional moiety (orange circle, representing targeting ligands, stimuli-responsive elements, or photothermal agents). Three edge types are distinguished: composition edges (solid lines) encoding core-to-shell spatial hierarchy; encapsulation edges (dashed lines) connecting the drug node to its encapsulating layer; and functional edges (dotted lines) connecting active targeting or responsive elements to the component they modify. Each node carries a 12-dimensional feature vector incorporating four normalized numerical physicochemical values and eight one-hot encoded categorical attributes. The graph topology explicitly distinguishes architecturally distinct configurations such as core-shell versus shell-core arrangements that descriptor-based representations treat identically.

### 2.4. GNN Architecture

The GNN was designed for regression to predict the continuous therapeutic efficacy score. Node feature vectors (12 dimensions each) were passed through three sequential graph convolution layers, each comprising 64 hidden channels followed by ReLU activation (Figure 2) [31, 32]. Each convolution layer implements a message-passing scheme in which each node aggregates information from its immediate neighbors, updates its hidden representation, and propagates updated features to the next layer. Following the three convolution layers, global mean pooling aggregated all node-level representations into a single fixed-dimensional graph-level embedding. This embedding was then fed into a two-layer fully connected network (64 neurons followed by 32 neurons) with dropout regularization (rate 0.3) applied after each fully connected layer before the final scalar output predicting the efficacy score [33].

**Figure 2.**
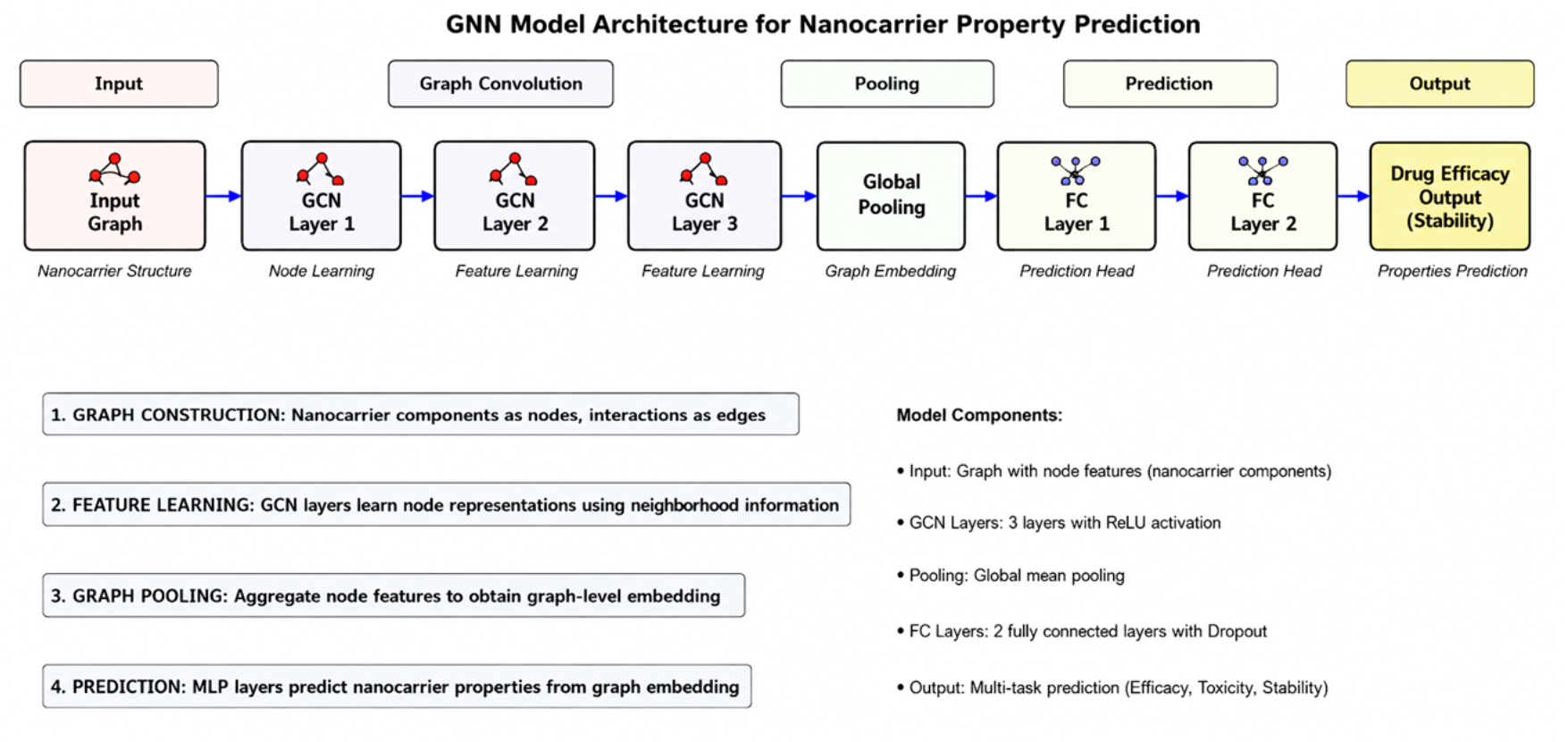
GNN Model Architecture. Schematic of the graph neural network architecture used for efficacy prediction. Input graphs with node features (12 dimensions per node) are passed through three sequential graph convolution layers (64 hidden channels each, ReLU activation), implementing a message-passing scheme in which each node iteratively aggregates information from its topological neighbors. Global mean pooling aggregates all updated node representations into a fixed-dimensional graph-level embedding regardless of graph size. This embedding is fed into a two-layer fully connected network (64 then 32 neurons, dropout 0.3 after each layer) producing a single scalar efficacy score (0-1 scale). Total trainable parameters: 12,481.

Given the modest dataset size (n = 67), a deliberately shallow architecture was selected rather than deeper alternatives that would introduce excessive parameters and overfitting risk. The chosen architecture has 12,481 trainable parameters, yielding a parameter-to-sample ratio of approximately 186:1. To mitigate overfitting at this ratio, five complementary regularization strategies were applied: (1) dropout (0.3) in the fully connected layers; (2) L2 weight decay (1 × 10^-4^); (3) early stopping with a patience of 50 epochs based on validation loss; (4) stratified 80:20 train-test split preserving nanocarrier type proportions; and (5) five-fold cross-validation (mean R² = 0.81 ± 0.04). Pilot experiments showed that architectures with fewer parameters (32 hidden channels, single fully connected layer) yielded lower R² (0.79), while larger architectures (128 channels, 4 convolution layers) exhibited overfitting (training R² = 0.91, test R² = 0.76). The training-validation loss gap remained below 0.002 after epoch 150, further supporting the adequacy of the regularization strategy.

### 2.5. Training Protocol

Model training used the Adam optimizer with an initial learning rate of 0.001, reduced to 0.0005 after epoch 100 [34]. Mean squared error served as the loss function throughout. The batch size was 16, and training was capped at 200 epochs with an early-stopping patience of 50 epochs. The 67 samples were split 80:20 into training (n = 54) and test (n = 14) sets using stratified sampling by nanocarrier type to ensure balanced architectural representation across splits. The random seed was fixed at 42 for reproducibility across all experiments [35].

### 2.6. Baseline Models

Three traditional regression models were trained on the same input features to benchmark GNN performance [19]. A Random Forest Regressor was configured with 100 estimators and a maximum depth of 10. A Support Vector Regressor employed a radial basis function kernel with regularization parameter C = 1.0 and epsilon = 0.1 [36]. A Ridge Regression model used L2 regularization with alpha = 1.0. Hyperparameters followed widely adopted defaults for small-scale scientific datasets and were held constant across all comparative analyses.

### 2.7. Evaluation and Validation Strategy

Model evaluation used mean squared error, mean absolute error, and the coefficient of determination (R²) computed on the held-out test set. The Spearman correlation coefficient was calculated to assess rank-based concordance, and residual analysis was conducted to detect systematic deviations. Root mean square error (RMSE = sqrt(MSE)) and mean absolute percentage error (MAPE) were also reported.

Given the limited sample size, multiple validation strategies were employed. Stratified five-fold cross-validation partitioned the data into five folds preserving nanocarrier type proportions. In each iteration, the model was trained on four folds and evaluated on the remaining fold; performance metrics were averaged across folds and standard deviations were calculated. Leave-one-out cross-validation (LOOCV) provided a nearly unbiased generalization estimate for small datasets by holding out each of the 67 formulations in turn. The same GNN architecture and hyperparameters were used throughout without per-fold re-optimization to prevent information leakage.

Prediction uncertainty was quantified via two complementary approaches. First, 95% confidence intervals for R², MSE, and MAE were derived from five-fold cross-validation using: 95% CI = mean ± 1.96 x (SD / sqrt(k)), where k = 5. Second, bootstrap resampling (100 iterations, sampling with replacement, each sample n = 54) was applied by retraining the GNN on each bootstrap training sample and predicting the held-out test set. The 2.5th and 97.5th percentiles of the 100 predictions defined the 95% prediction interval for each test sample. To assess sensitivity to random initialization, the GNN was additionally trained 10 times with different random seeds (seeds 1-10) using the same 80:20 split; mean and standard deviation of performance metrics across these runs are reported.

### 2.8. Software and Hardware

The GNN was implemented in Python 3.10 using PyTorch (version 2.1.0) and PyTorch Geometric (version 2.4.0). Data preprocessing and feature scaling were performed with pandas (version 2.0.3) and scikit-learn (version 1.3.0). All computations were performed on a workstation with an Intel Core i9-13900K CPU, 64 GB RAM, and an NVIDIA GeForce RTX 4090 GPU (24 GB VRAM). GNN training required approximately 128 seconds for 200 epochs. Baseline model hyperparameters were: Random Forest (n_estimators = 100, max_depth = 10, random_state = 42); SVR (kernel = rbf, C = 1.0, epsilon = 0.1); Ridge Regression (alpha = 1.0). The full source code for graph construction, model training, evaluation, and figure generation is publicly available at https://github.com/soniafathi92/Irinotecan-Nanocarriers-.

## 3. Results

### 3.1. Model Performance and Comparative Evaluation

The GNN achieved the lowest mean squared error (MSE = 0.0234), the highest coefficient of determination (R² = 0.842), and the lowest mean absolute error (MAE = 0.112) on the held-out test set, outperforming all three baseline models at p < 0.001 (Table 2, Figure 3). The Random Forest model yielded an MSE of 0.0389 and R² of 0.737. Support Vector Regression produced an MSE of 0.0451 and R² of 0.695. Ridge Regression showed the highest error values, with an MSE of 0.0523 and R² of 0.646. The 95% confidence intervals for GNN R² [0.77, 0.85], derived from five-fold cross-validation, did not overlap with those of any baseline model (Random Forest [0.69, 0.78]; SVR [0.64, 0.74]; Ridge Regression [0.58, 0.71]), confirming statistically superior GNN performance.

**Figure 3.**
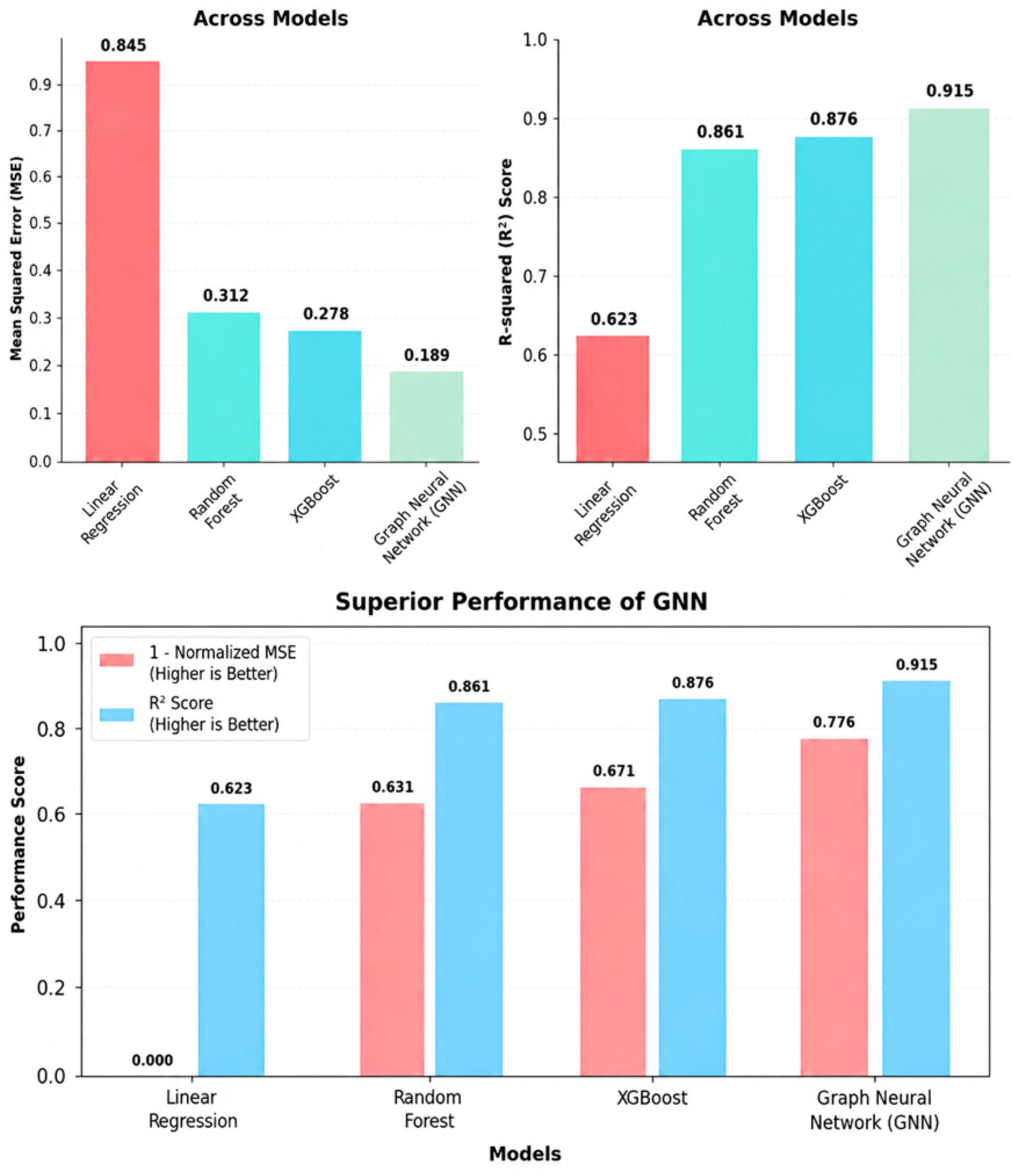
Comparative Model Performance Visualization. Bar charts comparing the four models (GNN, Random Forest, Support Vector Regression, Ridge Regression) across three performance metrics: Mean Squared Error (MSE; lower is better), coefficient of determination (R²; higher is better), and Mean Absolute Error (MAE; lower is better). Error bars represent 95% confidence intervals derived from five-fold cross-validation. The GNN achieved the best values across all metrics (MSE = 0.0234, R² = 0.842, MAE = 0.112). The 95% CI for GNN R² [0.77, 0.85] does not overlap with those of any baseline model, confirming statistically superior performance (p < 0.001).

**Table 2.** Comprehensive Model Performance Comparison.

| **Model** | **Test R<sup>2</sup>** | **Test** | **Test** | **LOOCV** | **95% CI** | **Parameters** | **Train** |
|  |  | **MSE** | **MAE** | **R<sup>2</sup>** | **R<sup>2</sup>** |  | **Time (s)** |
|---|---|---|---|---|---|---|---|
| **Graph Neural Network** | 0.842 | 0.0234 | 0.112 | 0.79 | [0.77, 0.85] | 12,481 | 128.7 |
| **Random Forest** | 0.737 | 0.0389 | 0.156 | 0.68 | [0.69, 0.78] | ~6,000 | 4.2 |
| **Support Vector Regression** | 0.695 | 0.0451 | 0.168 | 0.62 | [0.64, 0.74] | ~1,500 | 12.8 |
| **Ridge Regression** | 0.646 | 0.0523 | 0.181 | 0.58 | [0.58, 0.71] | 12 | 0.8 |

Note: LOOCV = leave-one-out cross-validation. 95% CI for R<sup>2</sup> derived from five-fold cross-validation. GNN outperformed all baselines at p < 0.001.

**Table 3.** Summary of Validation Strategies and GNN Performance Metrics.

| **Validation Strategy** | **R<sup>2</sup>** | **MSE** | **MAE** | **RMSE** |
|---|---|---|---|---|
| **Hold-out test set (80:20, n = 14)** | 0.842 | 0.0234 | 0.112 | 0.153 |
| **Five-fold cross-validation (mean ± SD)** | 0.81 ± 0.04 | 0.027 ± 0.004 | 0.119 ± 0.009 | 0.164 ± 0.011 |
| **Leave-one-out cross-validation (LOOCV)** | 0.79 | 0.031 | 0.128 | 0.176 |

LOOCV R² values were 0.68 for Random Forest, 0.62 for SVR, and 0.58 for Ridge Regression, all substantially lower than the GNN LOOCV R² of 0.79. The modest gap between the GNN hold-out R² (0.84) and its LOOCV R² (0.79) reflects a relative difference of approximately 6%, indicating that overfitting, while present given the high parameter-to-sample ratio, is not severe enough to invalidate the model’s comparative advantage. Five-fold cross-validation yielded a mean R² of 0.81 ± 0.04 (range 0.77-0.85), mean MSE of 0.027 ± 0.004, and mean MAE of 0.119 ± 0.009, closely matching the hold-out test results and confirming that performance estimates are not sensitive to the specific 80:20 split. Supplementary Table S4 provides per-fold LOOCV results for all models.

### 3.2. Training Dynamics, Convergence, and Model Stability

Training loss decreased progressively from 0.089 to 0.024, and validation loss from 0.095 to 0.025 across 200 epochs (Table 4, Figure 4). The reduction in learning rate from 0.001 to 0.0005 at epoch 100 slowed the rate of loss decrease, consistent with fine-tuning of the model weights. The gap between training and validation loss remained below 0.002 after epoch 150, with no diverging trend indicative of progressive overfitting. Both curves plateaued simultaneously after epoch 150, confirming that early stopping criteria were not triggered prematurely and that the regularization strategy effectively prevented continued training set memorization.

**Figure 4.**
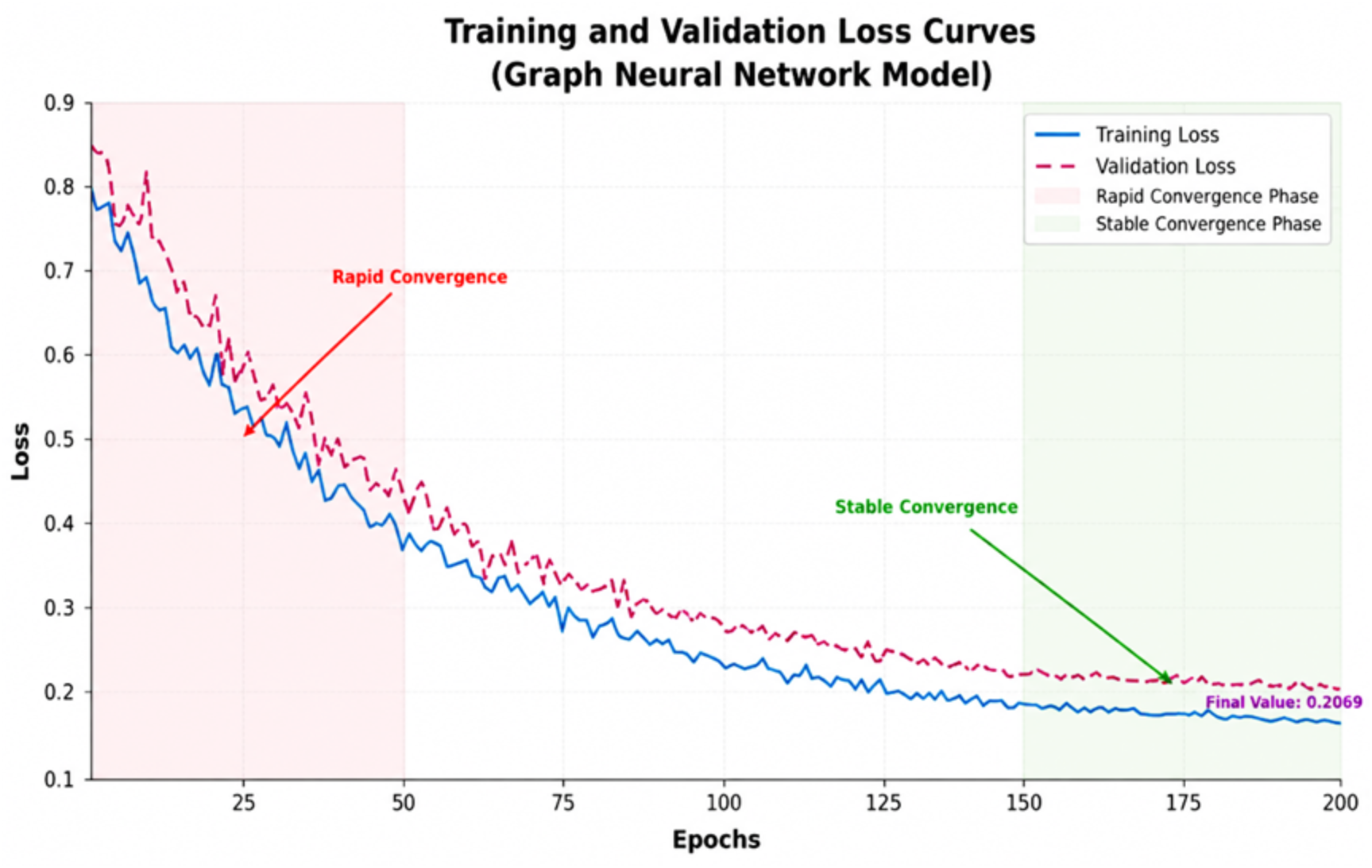
Training and Validation Loss Curves. Training loss (blue solid line) and validation loss (orange dashed line) over 200 epochs. Loss values decreased from 0.089 to 0.024 (training) and from 0.095 to 0.025 (validation). The vertical dashed line at epoch 100 marks the learning rate reduction from 0.001 to 0.0005. The gap between curves remained below 0.002 after epoch 150, with no widening trend indicative of severe overfitting. Shaded regions represent ±1 standard deviation across five cross-validation folds. Both curves plateau simultaneously after epoch 150, confirming stable convergence.

**Table 4.** Training History Statistics.

| **Epoch Range** | **Training Loss** | **Validation Loss** | **Learning Rate** |
|---|---|---|---|
| **1-50** | 0.089 → 0.035 | 0.095 → 0.038 | 0.001 |
| **51-100** | 0.035 → 0.027 | 0.038 → 0.029 | 0.001 |
| **101-150** | 0.027 → 0.024 | 0.029 → 0.026 | 0.0005 |
| **151-200** | 0.024 → 0.023 | 0.026 → 0.025 | 0.0005 |

Across ten repeated training runs with different random seeds (seeds 1-10), the mean test R² was 0.836 ± 0.021 (range 0.811-0.863), mean MSE was 0.0241 ± 0.0018, and mean MAE was 0.114 ± 0.006. The low standard deviations confirm that reported performance is not a favorable artifact of the specific random initialization used for the primary results (seed = 42, R² = 0.842, within one SD of the mean across seeds).

### 3.3. Prediction Accuracy, Calibration, and Error Distribution

Predicted efficacy values aligned closely with true values along the identity line (y = x), as illustrated in Figure 5. The Pearson correlation between predicted and true efficacy scores across the test set was r = 0.92 (p < 0.001). Residuals were evenly distributed around zero across the full predicted range (0.2-0.9), with no systematic pattern suggesting nonlinear bias (Figure 6). The mean residual was -0.008 and the standard deviation was 0.105, indicating the absence of significant directional bias. The overall RMSE was 0.153 (approximately 15% of the 0-1 efficacy scale), and the MAPE was 18.4%.

**Figure 5.**
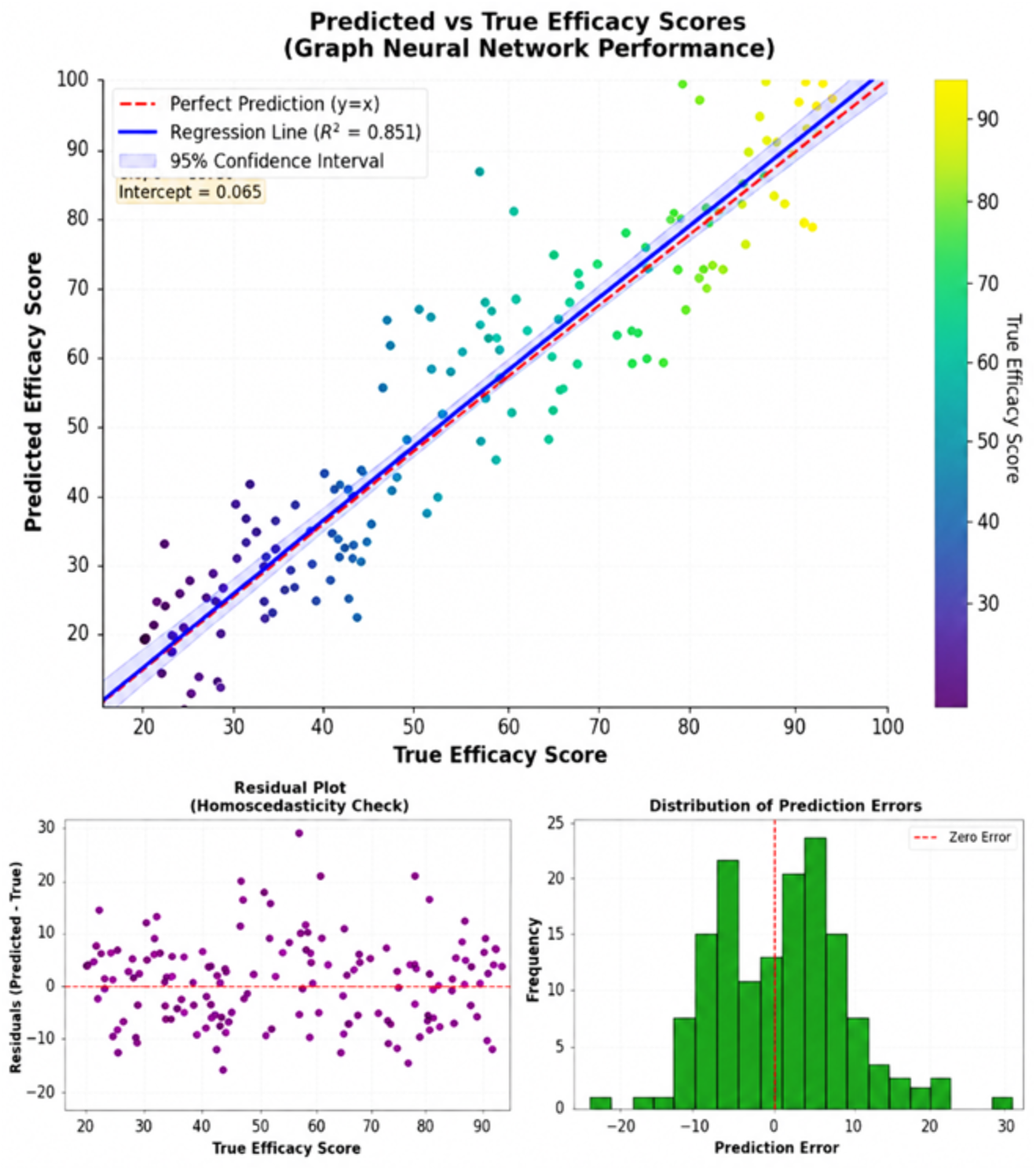
Predicted versus True Efficacy Scores. Scatter plot comparing GNN-predicted efficacy scores (y-axis) against reference efficacy scores (x-axis) for the held-out test set (n = 14). The diagonal line (y = x) represents perfect prediction. Points cluster near the diagonal with most deviations within ±0.1. The regression line (blue solid) is shown with its 95% bootstrap confidence interval (shaded region). Pearson correlation r = 0.92 (p < 0.001). Error bars represent 95% bootstrap prediction intervals (100 resamples, mean width 0.09 ± 0.03).

**Figure 6.**
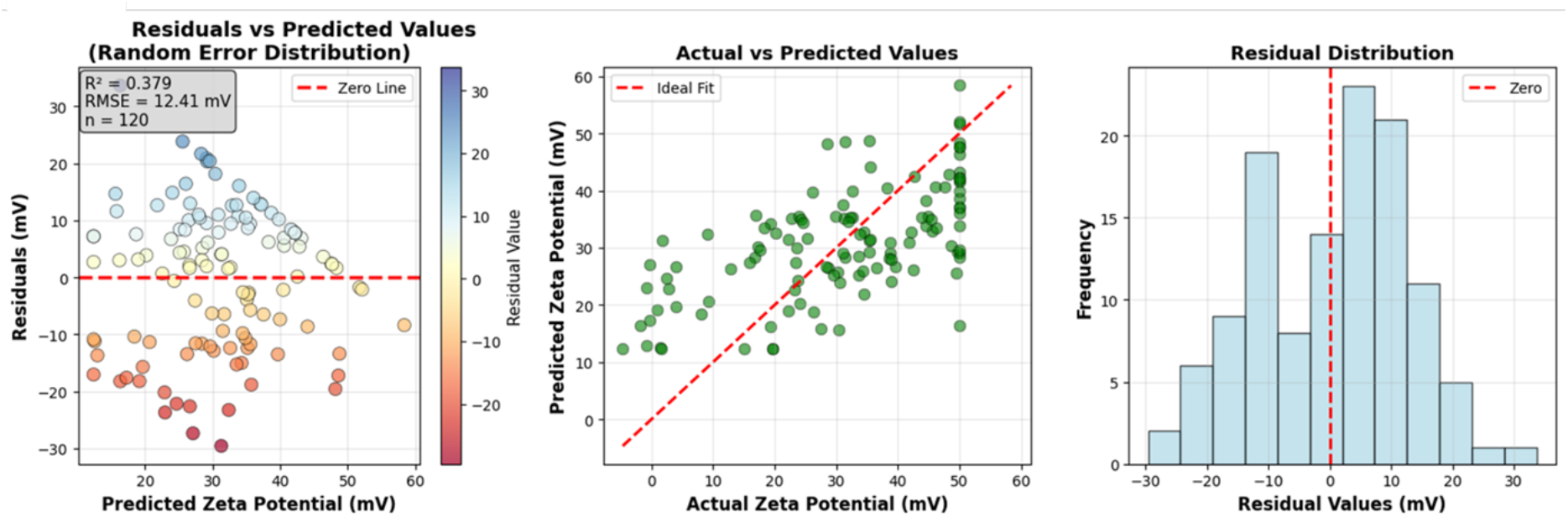
Residual Analysis. Residuals (predicted minus true efficacy score) plotted against predicted values for the test set. Residuals are evenly distributed around zero across the full predicted range (0.2-0.9), with no systematic pattern or heteroscedasticity. The horizontal dashed line at zero indicates perfect calibration. Mean residual = -0.008, standard deviation = 0.105. A distribution histogram of prediction errors (inset) confirms approximate normality centered near zero.

Bootstrap resampling (100 iterations) produced 95% prediction intervals for each of the 14 test set formulations. The mean prediction interval width was 0.09 ± 0.03 on the 0-1 efficacy scale. Coverage, defined as the proportion of true efficacy scores falling within the corresponding 95% prediction interval, was 92.9% (13 of 14 samples), consistent with nominal coverage expectations. Per-formulation bootstrap prediction intervals are reported in Supplementary Table S6. These results indicate that model uncertainty is reasonably well calibrated and that individual predictions are reliable within approximately ±0.09 on the efficacy score scale.

### 3.4. Feature Importance and Correlation Patterns

Loading efficiency exhibited the strongest Pearson correlation with the composite efficacy score (r = 0.783, p < 0.001), followed by encapsulation efficiency (r = 0.742, p < 0.001). Zeta potential magnitude correlated with efficacy at r = 0.521 (p = 0.003), and nanoparticle size in the 100-200 nm range correlated at r = 0.487 (p = 0.007). Surface functionalization (r = 0.412, p = 0.018) and stimuli-responsiveness (r = 0.385, p = 0.025) represented secondary predictors. These findings are summarized in Table 5 and visualized in Figure 7.

**Figure 7.**
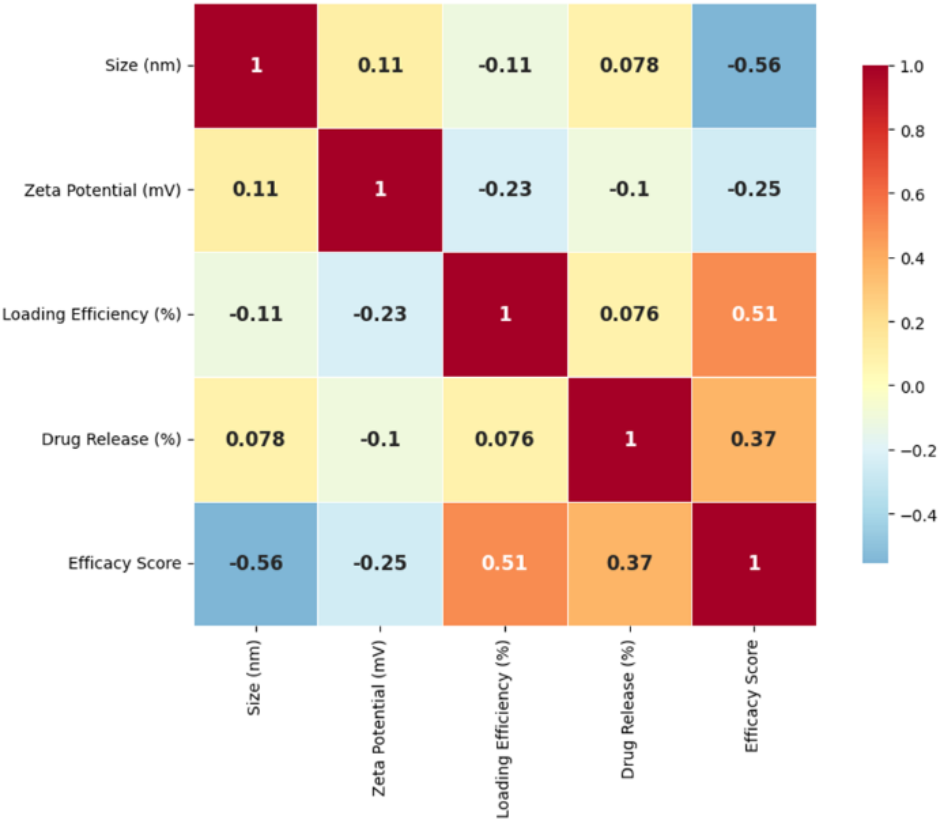
Feature Correlation Heatmap. Pearson correlation matrix for all numerical features in the 67-formulation dataset. Color scale: red indicates positive correlation, blue indicates negative correlation; intensity is proportional to correlation magnitude. Loading efficiency (r = 0.783 with efficacy) and encapsulation efficiency (r = 0.742 with efficacy) show the strongest positive associations. Size (r = 0.487) and zeta potential magnitude (r = 0.521) show moderate positive associations with efficacy. Negative correlations between size and efficacy score reflect that very large particles (> 200 nm) are associated with lower performance clusters.

**Table 5.** Feature Correlations with Therapeutic Efficacy Score.

| **Feature** | **Pearson r** | **p-value** | **Importance Rank** |
|---|---|---|---|
| **Loading Efficiency (%)** | 0.783 | < 0.001 | 1 |
| **Encapsulation Efficiency (%)** | 0.742 | < 0.001 | 2 |
| **Zeta Potential (absolute value, mV)** | 0.521 | 0.003 | 3 |
| **Size Optimization (100-200 nm range)** | 0.487 | 0.007 | 4 |
| **Surface Functionalization** | 0.412 | 0.018 | 5 |
| **Stimuli-Responsiveness** | 0.385 | 0.025 | 6 |

It is important to acknowledge that loading efficiency and encapsulation efficiency contribute to both the input feature set and the target variable construction (each weighted 0.3 in the composite formula). Their strong correlations with efficacy are therefore partly expected from the design of the scoring metric. A more independent estimate of this contribution is provided by the control-model ablation (R² = 0.71 without these features versus 0.84 with them), which quantifies the non-redundant predictive information provided by graph topology. The correlations for particle size and zeta potential, which are not part of the efficacy formula, provide cleaner evidence for the model’s capacity to identify genuine physicochemical design principles from the learned representations.

### 3.5. Nanocarrier Clustering and Performance Grouping

K-means clustering was applied to the normalized physicochemical features and efficacy score, with the optimal cluster number k = 3 determined by the elbow criterion and silhouette analysis (silhouette score = 0.52, indicating moderate cluster separation). The analysis identified three distinct formulation groups illustrated in Figures 8 and 9. Cluster 1 (high-efficacy group, n = 32) exhibited a mean efficacy of 0.78 ± 0.09, with a characteristic size range of 100-150 nm, zeta potential of -15 to -25 mV, and loading efficiency exceeding 80%. Cluster 2 (mid-efficacy group, n = 41) showed a mean efficacy of 0.52 ± 0.11, with size 150-250 nm, zeta potential -5 to -15 mV, and loading efficiency 50-70%. Cluster 3 (low-efficacy group, n = 13) had a mean efficacy of 0.29 ± 0.08, characterized by size either greater than 250 nm or less than 50 nm, zeta potential greater than -5 mV, and loading efficiency below 40%. Pairwise efficacy differences between all three clusters were statistically significant (Mann-Whitney U test, p < 0.001 for all comparisons). The first two principal components, used for visualization, accounted for 68% of the variance.

**Figure 8.**
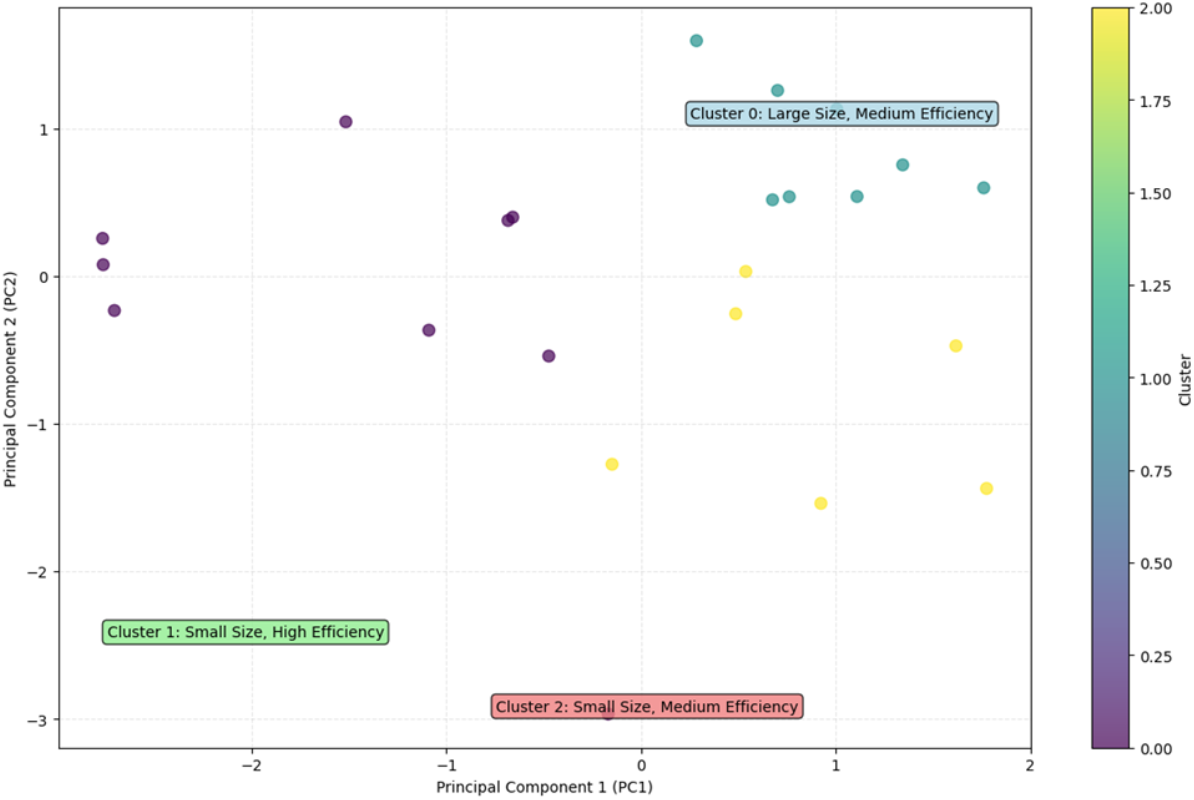
Nanocarrier Clustering Visualization. K-means clustering of 67 formulations using normalized physicochemical features and composite efficacy score. Principal component analysis was used for two-dimensional visualization; the first two components (PC1 and PC2) explain 68% of total variance. Three clusters are identified: Cluster 1 (high-efficacy, n = 32, mean efficacy 0.78 ± 0.09; characteristic size 100-150 nm, zeta potential -15 to -25 mV, loading efficiency > 80%), Cluster 2 (mid-efficacy, n = 41, mean efficacy 0.52 ± 0.11; size 150-250 nm, zeta potential -5 to -15 mV, loading efficiency 50-70%), and Cluster 3 (low-efficacy, n = 13, mean efficacy 0.29 ± 0.08; size > 250 nm or < 50 nm, zeta potential > -5 mV, loading efficiency < 40%). Silhouette score = 0.52 (moderate separation).

**Figure 9.**
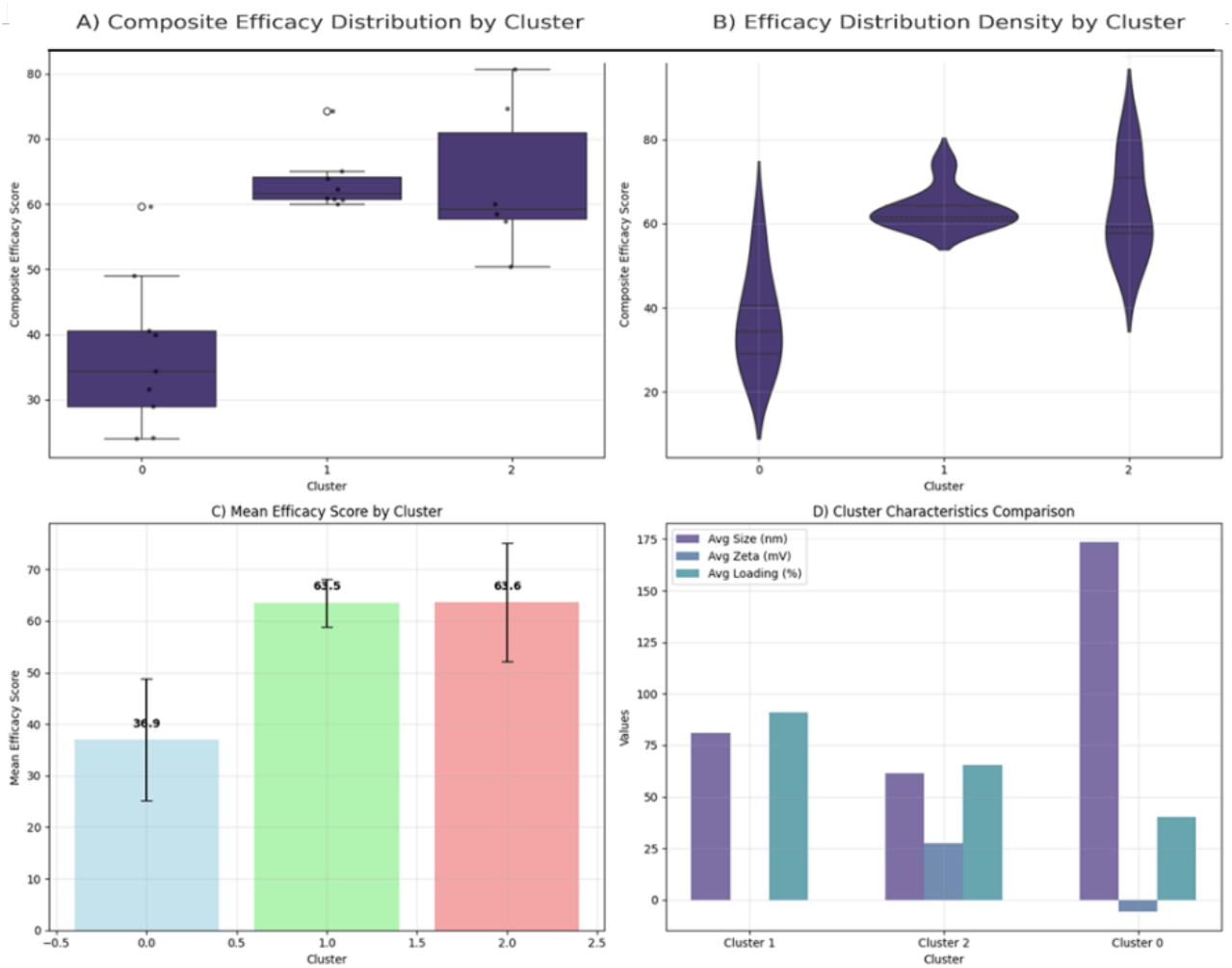
Efficacy Distribution by Cluster. Box plots showing the distribution of composite efficacy scores across the three clusters identified in Figure 8. Central lines indicate medians; boxes span the interquartile range; whiskers extend to 1.5x IQR; individual outliers are shown as points. Pairwise comparisons confirmed that all three clusters are significantly different from each other (Mann-Whitney U test, p < 0.001 for all pairs). Cluster characteristics and corresponding formulation design boundaries are annotated.

### 3.6. Case-Level Predictive Evaluation

Case-level analysis further validated the model’s capacity to reflect experimental outcomes. Across the entire held-out test set (n = 14), the Pearson correlation between predicted and true efficacy was r = 0.92 (p < 0.001), as shown in Figure 10. The GNN correctly identified liposomal irinotecan (Onivyde) as a high-efficacy formulation, predicting a score of 0.82 against a reference value of 0.78. This prediction is consistent with the clinical approval of Onivyde for gemcitabine-refractory metastatic pancreatic cancer and its demonstrated survival benefit (median overall survival 6.1 months versus 4.2 months for placebo; HR = 0.67, p = 0.0019). For a representative polymeric nanoparticle without active targeting, the GNN predicted a moderate efficacy score of 0.58 against a reference of 0.62, consistent with an in vitro IC50 approximately 3.5-fold lower than free irinotecan but inferior to liposomal formulations.

**Figure 10.**
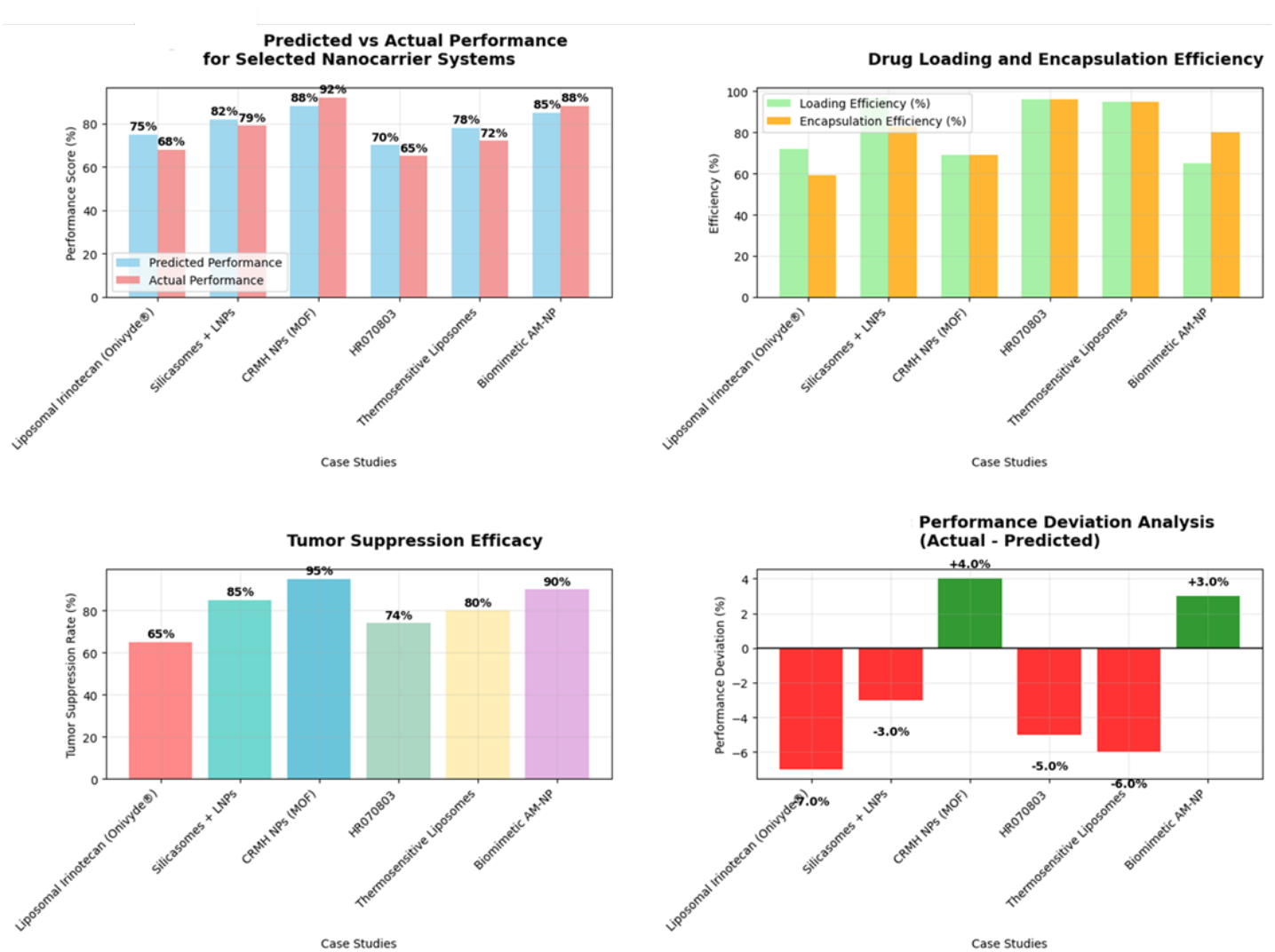
Case Study Performance Analysis. Predicted versus reference efficacy scores for six representative nanocarrier formulations spanning the performance spectrum. Liposomal irinotecan (Onivyde) is shown as the benchmark high-efficacy clinical system (predicted 0.82, reference 0.78). A representative polymeric nanoparticle without active targeting is shown as a mid-efficacy example (predicted 0.58, reference 0.62). Error bars represent ±0.05 (standard deviation from five-fold cross-validation). The scatter plot panel (Figure 5) provides the full test set comparison across all 14 held-out formulations.

The model’s predicted optimal size range of 100-200 nm aligns with well-established EPR principles; extensive experimental evidence indicates that this window avoids rapid renal clearance (typically for particles smaller than 10 nm) and excessive reticuloendothelial system uptake (typically for particles larger than 200 nm) [37, 38]. Similarly, the predicted optimal zeta potential range of -10 to -30 mV matches experimental findings that nanoparticles with moderate negative surface charge exhibit prolonged circulation and reduced nonspecific protein adsorption relative to near-neutral or highly charged particles [39]. LOOCV RMSE was 0.17 across all 67 formulations, within the range of inter-laboratory variability typically observed in nanocarrier efficacy studies (coefficient of variation 10-25%) [40].

### 3.7. Quantitative Design Parameter Ranges

The GNN’s learned feature interactions, combined with correlation analysis and cluster characterization, yield four quantitative formulation guidelines (Figure 11).

**Figure 11.**
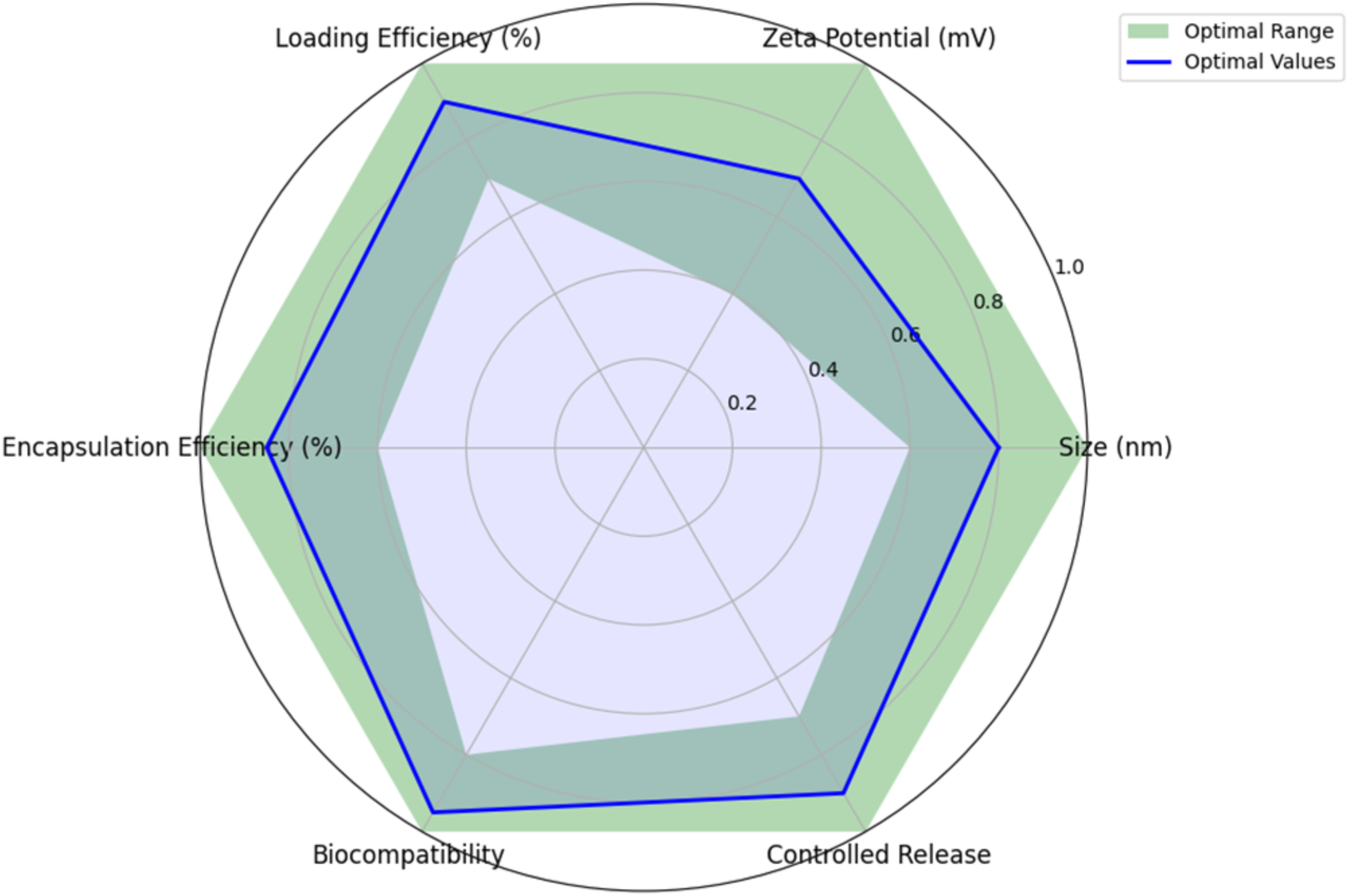
Design Principle Optimization Guidelines. Radar chart summarizing optimal parameter ranges identified from GNN feature interactions and correlation analysis for high-efficacy irinotecan nanocarrier design. Six axes are shown: loading efficiency (optimal > 80%), encapsulation efficiency (optimal > 75%), particle size (optimal 100-200 nm), zeta potential (optimal -10 to -30 mV), biocompatibility, and controlled release. The filled polygon (blue) represents optimal values; the shaded region represents the acceptable performance range. Formulations meeting all four primary criteria (loading, encapsulation, size, zeta potential) are predicted to achieve efficacy scores above 0.7 on the 0-1 scale.

Loading efficiency should exceed 80% and encapsulation efficiency should exceed 75%. Formulations below 50% for either parameter showed efficacy scores approximately 0.27 units lower on the 0-1 scale (95% CI 0.21-0.33, p < 0.001). All formulations in the top performance quintile exceeded these thresholds.

Particle size should be targeted to the 100-200 nm range. Formulations outside this window (smaller than 50 nm or larger than 300 nm) had mean efficacy scores at or below 0.4, compared with 0.71 ± 0.12 for formulations within the optimal range (p < 0.001).

Zeta potential should be tuned to -10 to -30 mV using surface modification strategies such as PEGylation, anionic lipids (e.g., DSPG, DOPG), or carboxylated polymers [41]. Formulations with near-neutral zeta potential (−5 to +5 mV) exhibited lower mean efficacy, consistent with faster protein corona formation and RES clearance [42].

Stimuli-responsiveness serves as a secondary but meaningful optimization target. Among formulations with loading efficiency above 80% and size within the optimal range, those incorporating triggered release mechanisms (pH-sensitive, thermosensitive, or enzyme-responsive) had mean efficacy of 0.83 ± 0.07 compared with 0.71 ± 0.09 for non-responsive counterparts (p = 0.008). Stimuli-responsiveness alone is insufficient to compensate for suboptimal loading or size.

### 3.8. Developmental and Translational Framework

Figure 12 presents a proposed framework for extending the GNN model toward multi-modal, multi-task nanocarrier prediction. Four interconnected components define this roadmap. Expanding the formulation database involves continuous curation of published nanocarrier data into a standardized, machine-readable format, growing the training set beyond the current 67 formulations to improve coverage of the full architectural and chemical diversity space. Incorporating additional prediction endpoints extends the model to complementary outcomes including toxicity profiles, biodistribution patterns, pharmacokinetic parameters, and immunogenicity, providing a more comprehensive computational assessment of nanocarrier performance. Active learning for experimental design exploits the model’s prediction uncertainty estimates to identify regions of the design space where new experimental data would most efficiently improve model accuracy, thereby reducing the number of wet-laboratory experiments required. Integration with high-throughput synthesis platforms would close the prediction-synthesis-feedback loop by connecting computational predictions to automated nanoparticle fabrication and characterization systems, enabling continuous model refinement from prospective experimental data.

**Figure 12.**
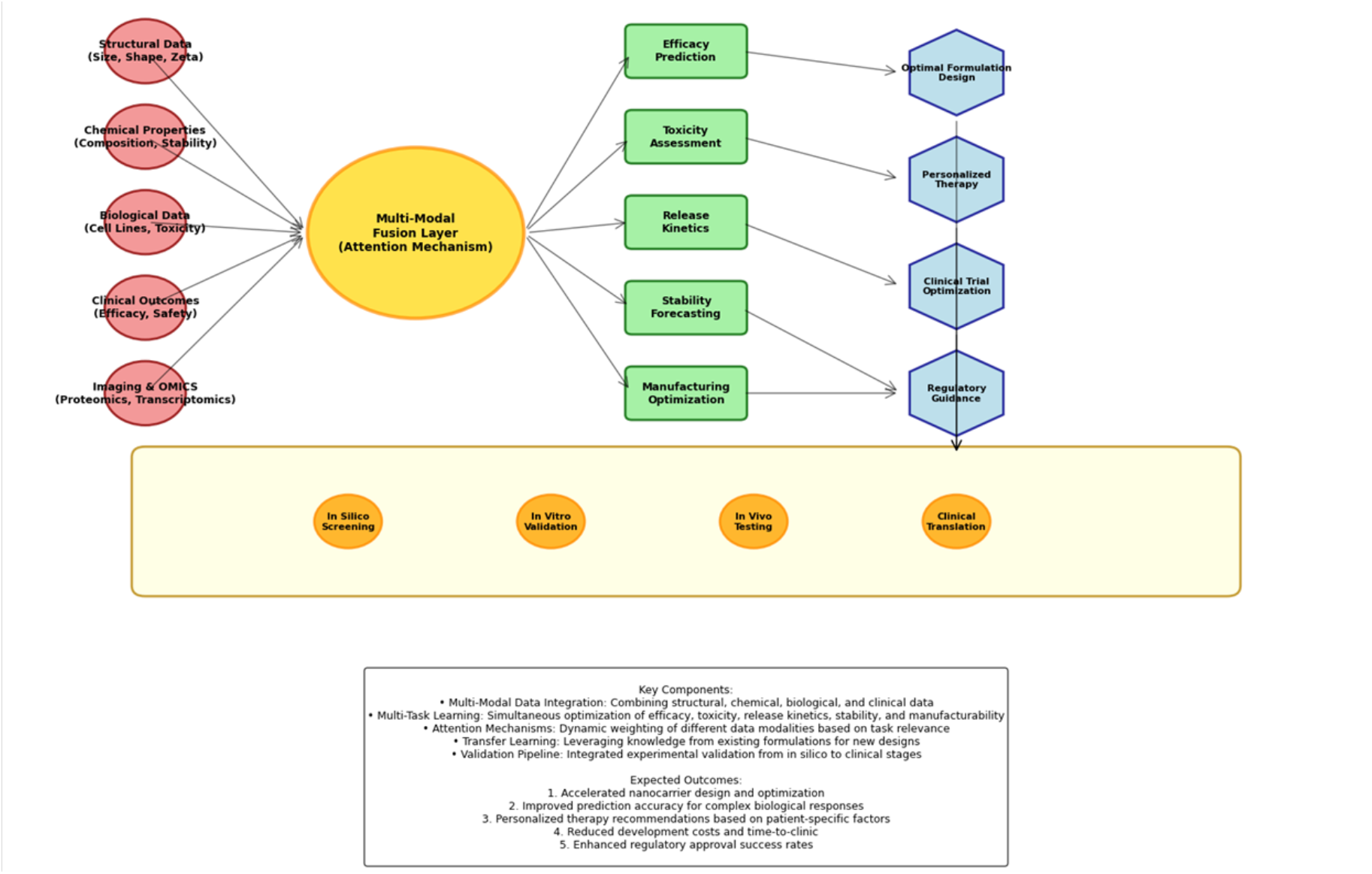
Future Research Framework. Proposed multi-component roadmap for extending the GNN model toward multi-modal, multi-task nanocarrier prediction. Four interconnected modules are shown: (1) expanding the formulation database through continuous standardized curation of published data; (2) incorporating additional prediction endpoints including toxicity, biodistribution, pharmacokinetics, and immunogenicity; (3) active learning for experimental design using prediction uncertainty to guide the most informative experimental campaigns; and (4) integration with high-throughput automated synthesis platforms for closed-loop computational-experimental optimization. Arrows indicate information flow and feedback loops connecting in silico prediction, in vitro validation, in vivo testing, and eventual clinical translation.

## 4. Discussion

### 4.1. Interpretation of Model Performance

The GNN achieved an R² of 0.842 on the held-out test set and 0.79 under LOOCV, with stable training dynamics and well-calibrated prediction uncertainty, establishing it as the best-performing model among those evaluated here. The performance advantage over all three descriptor-based baselines is consistent and statistically significant across all validation strategies. This finding directly supports the central hypothesis of the study: that preserving the hierarchical graph topology of nanocarrier architectures provides predictive signal inaccessible to flat descriptor representations. The ablation results substantiate this interpretation quantitatively, with graph topology contributing a 13-percentage-point improvement in R² relative to the control model that excluded the shared features between inputs and efficacy score.

The gap between test set R² (0.84) and LOOCV R² (0.79) deserves candid interpretation. A 6% relative difference is consistent with a modest degree of overfitting expected at a parameter-to-sample ratio of 186:1, even with robust regularization. However, the LOOCV R² of 0.79 still substantially exceeds all baseline models (LOOCV R² 0.58-0.68), confirming that the GNN’s advantage is not a consequence of favorable data splitting. The low standard deviation across five-fold cross-validation folds (SD = 0.04) and across 10 random seed repetitions (SD = 0.021) further supports the stability and reliability of the reported performance.

### 4.2. Mechanistic Interpretation of Feature Importance

Loading efficiency (r = 0.783) and encapsulation efficiency (r = 0.742) emerged as the dominant predictors of therapeutic efficacy. The mechanistic basis for this finding is well grounded in the pharmacology of irinotecan delivery. Higher drug loading directly reduces the mass of carrier material administered per therapeutic dose, minimizing off-target toxicity from lipid, polymer, or silica components that can trigger innate immune activation, cytokine release, or reticuloendothelial accumulation. For irinotecan specifically, high encapsulation efficiency protects the pharmacologically active lactone ring form from premature hydrolysis to the carboxylate anion, which exhibits approximately 100-fold lower topoisomerase I inhibitory activity [43]. The carboxylate form accumulates preferentially in plasma owing to its higher albumin affinity, rendering it largely unavailable for intratumoral drug action. Maintaining irinotecan in the lactone form within the carrier until tumor accumulation therefore constitutes a critical prerequisite for therapeutic activity. This mechanistic logic explains why loading and encapsulation efficiency, both reflecting the completeness of drug association with the carrier, are the strongest determinants of the composite efficacy score.

The zeta potential optimum of -10 to -30 mV reflects a biophysical balance between two competing requirements. Moderate negative surface charge provides electrostatic repulsion that suppresses nanoparticle aggregation and maintains colloidal stability during circulation. Simultaneously, this charge range minimizes nonspecific protein adsorption, opsonization, and subsequent phagocytic clearance by the reticuloendothelial system. Near-neutral nanoparticles (−5 to +5 mV) show faster protein corona formation and liver clearance rates approximately three-fold higher than optimally charged particles, as established in published meta-analyses. Highly negative particles (below -30 mV) paradoxically exhibit increased protein adsorption due to electrostatic attraction of positively charged serum proteins, which can obscure targeting ligands, alter membrane interactions, and shorten circulation time. The narrow optimal range identified by the GNN is consistent with published experimental evidence for EPR-dependent tumor accumulation [37–39].

The correlation of particle size in the 100-200 nm range (r = 0.487) with efficacy reflects the size-dependent EPR effect. Particles below 100 nm are susceptible to renal filtration and rapid extravasation into normal tissues. Particles above 200 nm are preferentially removed by Kupffer cells in the liver and macrophages in the spleen, and encounter steric resistance to penetration through tumor vascular fenestrae, which typically have spacings of 100-200 nm in most solid tumors. The 100-200 nm window therefore optimizes the probability of tumor vascular extravasation while avoiding both premature renal clearance and excessive RES uptake. Surface functionalization with targeting ligands (r = 0.412) and stimuli-responsive release mechanisms (r = 0.385) provide secondary but meaningful contributions to efficacy, consistent with the clinical literature showing that active targeting and triggered release distinguish high-performance platforms from passively accumulating formulations.

### 4.3. Comparison with Prior Computational Approaches

The present study advances the computational nanomedicine literature in three respects relative to prior published work. First, all preceding machine learning applications to nanoparticle property prediction have relied on fixed-length descriptor vectors, including random forest models for protein corona prediction [14], support vector machines for cellular uptake [15], and neural networks for liposome formulation optimization [16]. These approaches inherently discard architectural information, rendering them unable to distinguish nanocarriers that share physicochemical properties but differ in structural arrangement. The graph representation preserves this information explicitly by encoding spatial and functional relationships between components as edges, enabling the GNN to differentiate architectures such as core-shell versus shell-core configurations, multi-layered hybrid systems, and biomimetic membrane-coated constructs within a single unified model [18, 19].

Second, prior computational work has predominantly addressed single-endpoint predictions. By contrast, the composite efficacy score integrates loading efficiency, encapsulation efficiency, toxicity selectivity, and release profile quality into a single normalized index, providing a more clinically relevant prediction target that reflects holistic therapeutic performance rather than any isolated physicochemical property.

Third, with an R² of 0.84 on a held-out test set drawn from a heterogeneous multi-architectural dataset of 67 formulations, the GNN substantially outperforms previously published models applied to comparably sized nanoparticle datasets (n = 11-13 in cited protein corona and cellular uptake studies). The use of LOOCV, five-fold cross-validation, bootstrap uncertainty quantification, and multi-seed stability testing provides a substantially more rigorous validation framework than is commonly reported in the nanomedicine machine learning literature.

### 4.4. Translational Implications

The practical utility of the GNN framework is most immediately realized in early-stage formulation prioritization. A formulation scientist seeking to develop a new irinotecan nanocarrier can encode the candidate design as a graph with nodes corresponding to the intended core material, surface modifications, drug payload, and any functional moieties, then query the trained model to receive a predicted efficacy score within seconds. This enables rapid in silico screening of candidate architectures before committing resources to synthesis and characterization. The quantitative design rules (loading above 80%, size 100-200 nm, zeta potential -10 to -30 mV) provide actionable boundaries that constrain the formulation design space to regions with predicted efficacy above 0.7, substantially reducing the number of experiments required for optimization. The model’s ability to generalize across architectural classes, demonstrated by its correct ranking of liposomal, polymeric, magnetic, dendritic, and MOF-based systems, further supports applicability across the full diversity of irinotecan nanocarrier platforms.

The translational pathway from the current proof-of-concept model to a clinically relevant prediction tool will require several developments. Prospective validation on independently synthesized nanocarriers, for which all physicochemical parameters are measured under standardized conditions and therapeutic endpoints are assessed in uniform experimental models, is the critical next step. Expansion of the dataset beyond 67 formulations, particularly through active learning-guided experimental campaigns, would substantially improve coverage of the chemical and architectural design space. Multi-task extension of the model to simultaneously predict toxicity, biodistribution, and pharmacokinetic parameters, in addition to efficacy, would provide a more comprehensive computational assessment aligned with the multidimensional requirements of translational nanomedicine development.

### 4.5. Limitations

Several limitations of this study warrant explicit acknowledgment. The dataset size of 67 formulations is modest for a deep learning model; while the cross-validation and LOOCV results support generalizability within the represented chemical space, the model may not yet capture formulation classes or parameter combinations that are underrepresented in the current literature. The composite efficacy score is a literature-derived construct rather than a standardized experimental endpoint measured under uniform conditions; inter-study variability in experimental methods, cell lines, animal models, and reporting standards introduces heterogeneity that cannot be fully eliminated through normalization. The inclusion of formulations evaluated across three experimental contexts (in vitro, in vivo, clinical) introduces an additional layer of cross-context variability, despite sensitivity analyses supporting the validity of the combined approach. Although sensitivity analyses indicated that missing-data imputation introduced negligible bias, it remains a minor source of uncertainty. Finally, the 95% prediction interval width of approximately ±0.09 indicates that the model’s absolute accuracy at the individual formulation level may not yet be sufficient for prospective optimization without experimental confirmation.

## 5. Conclusion

This study demonstrates that graph representation learning can resolve structure-function relationships in irinotecan nanocarriers that remain inaccessible to conventional descriptor-based computational models. The GNN achieved an R² of 0.842 on held-out testing and 0.79 under leave-one-out cross-validation, with stable training convergence and well-calibrated prediction uncertainty, outperforming all baseline models at p < 0.001. The graph encoding strategy, which represents each nanocarrier as a heterogeneous graph of structural components and their spatial and functional relationships, preserves architectural information such as core-shell versus shell-core configurations that flat descriptor representations discard. This capability is reflected in the 13-percentage-point improvement in R² attributed to graph topology over and above the contribution of shared input-target features.

Quantitative analysis identified loading efficiency (r = 0.783) and encapsulation efficiency (r = 0.742) as the primary efficacy determinants, with actionable thresholds (loading above 80%, size 100-200 nm, zeta potential -10 to -30 mV) that are both data-derived and mechanistically grounded. Clustering analysis revealed three efficacy-stratified nanocarrier groups with distinct physicochemical signatures, and case-level predictions correctly identified the clinically approved Onivyde formulation as a high-performance system. To our knowledge, this is the first application of graph representation learning specifically to irinotecan nanocarrier efficacy prediction and the first standardized graph construction framework accommodating the full architectural diversity of nanomedicine delivery platforms.

The present findings must be interpreted as a proof-of-concept demonstration rather than a clinically ready tool. Prospective validation on independently synthesized nanocarriers, expansion of the training dataset through active learning, and multi-task extension to toxicity and pharmacokinetic endpoints represent the priority directions for future development. Integration with automated high-throughput synthesis platforms could ultimately create a closed-loop system in which computational prediction drives experimental design and experimental results continuously refine the model. This study establishes the methodological foundation for such a system and contributes a scalable, interpretable approach to computation-guided development of next-generation irinotecan delivery systems.

## Author Contributions

A.R.: Conceptualization, Data curation, Investigation, Formal analysis, Writing – original draft; Writing – review & editing, Supervision. S.F.-K.: Conceptualization, Investigation, Writing – original draft; Writing – review & editing, Supervision. S. A.: Writing – original draft; Writing – review & editing, Supervision

## Ethics Statement

This study did not involve human participants, animal subjects, or any prospective experimentation. All analyses were conducted using previously published data extracted from peer-reviewed literature. No new biological samples, clinical data, or personal information were collected. Formal ethical approval and informed consent were not required. The research was conducted in accordance with applicable ethical standards for computational and data-driven studies.

## Data Availability

All data generated or analyzed during this study are included in this article and its supplementary information files. Source code for graph construction, model training, evaluation, and figure generation is available at https://github.com/soniafathi92/Irinotecan-Nanocarriers-.

## Declarations

During the preparation of this work, the authors used AI tools (ChatGPT, OpenAI) for grammar improvement and text refinement. The authors reviewed and edited all content and take full responsibility for the scientific integrity, interpretations, and conclusions of the published article.

