## Supplementary Material for "Graph Representation Learning for Predicting Irinotecan Nanocarrier Therapeutic Efficacy: A Physics-Informed Computational Framework"

### Supplementary Methods

#### SM1. Systematic Literature Search and Data Extraction Protocol

The literature search was conducted independently by two authors (A.R. and S.F-K.) using three electronic databases: PubMed, Scopus, and Web of Science. Searches were performed in March 2025 using the following Boolean query:

*("irinotecan nanocarrier" OR "SN-38 nanoparticle" OR "liposomal irinotecan" OR "nanoliposomal irinotecan" OR "irinotecan-loaded" OR "SN-38 loaded") AND ("physicochemical characterization" OR "drug delivery" OR "antitumor efficacy")*

Inclusion criteria: (1) original peer-reviewed research articles; (2) original formulations of irinotecan or SN-38 nanocarriers; (3) reporting of at least four of the following quantitative parameters: particle size, zeta potential, loading efficiency (%), encapsulation efficiency (%), and any efficacy metric (in vitro cytotoxicity IC50, in vivo tumor volume reduction, or clinical response rate); (4) publication in English.

Exclusion criteria: (1) studies reporting drug release data only without an efficacy endpoint; (2) studies using irinotecan or SN-38 as a comparator rather than primary payload; (3) studies lacking sufficient quantitative data for feature extraction; (4) review articles, editorials, conference abstracts, and book chapters.

Data extraction was performed by one author and verified by the second. For numerical parameters reported as ranges, the midpoint value was used. For qualitative parameters (thermodynamic stability, biocompatibility/biodegradability, drug release profile, stimuli-responsiveness, cellular uptake mechanism, and selective toxicity), two authors independently applied the standardized classification scheme detailed in Supplementary Table S3. Inter-rater agreement was assessed using Cohen's kappa coefficient; disagreements (fewer than 10% of entries) were resolved by consensus discussion.

#### SM2. Graph Construction Algorithm

For each nanocarrier formulation, graph construction followed the protocol below:

Step 1 – Component identification. All structurally distinct components reported in the source publication were identified and classified into one of four node types: (a) core node for the primary structural scaffold; (b) shell/coating node for any surface modification layer; (c) drug node for the therapeutic payload; (d) functional node for active targeting moieties or stimuli-responsive elements.

Step 2 – Node feature assignment. Each node was assigned a 12-dimensional feature vector. Dimensions 1-4 contain normalized numerical properties (particle size and zeta potential assigned to the core node; loading efficiency and encapsulation efficiency assigned to the drug node; remaining numerical descriptors distributed to the most contextually appropriate node). Dimensions 5-12 contain one-hot encoded categorical attributes (material class, morphology, charge type, biodegradability, targeting mechanism, stimuli-responsiveness, biocompatibility rating, and source organism for biomimetic systems).

Step 3 – Edge assignment. Edges were defined from explicit spatial and functional descriptions in the source publications: composition edges (type 0) connecting core to shell in hierarchical order; encapsulation edges (type 1) connecting the drug node to its encapsulating layer; functional edges (type 2) connecting targeting or responsive functional nodes to the components they modify.

Step 4 – Edge feature assignment. Each edge carries a 4-dimensional feature vector: three dimensions for one-hot edge type encoding, and one binary dimension indicating covalent (1) versus non-covalent (0) attachment.

Step 5 – Validation. Each constructed graph was reviewed to confirm: (i) no isolated nodes; (ii) correct edge directionality reflecting structural hierarchy; (iii) consistency between the node type assignments and the original source text.

Graph construction was implemented in Python using NetworkX for data representation and PyTorch Geometric for conversion to the GNN input format. The complete graph construction code is available at https://github.com/soniafathi92/Irinotecan-Nanocarriers-.

#### SM3. Efficacy Score Normalization Protocol

Given the heterogeneous experimental contexts in the dataset (in vitro cytotoxicity, in vivo tumor models, clinical studies), a standardized normalization protocol was applied to render all efficacy metrics comparable on a 0-1 scale before composite score calculation.

In vitro cytotoxicity ($n = 42$): The IC50 ratio (free drug IC50 / nanocarrier IC50) was used as the primary efficacy metric. This ratio reflects how much more potent the nanoformulation is relative to free drug. Ratios were mapped to the 0-1 scale using the logistic function: $\text{normalized score} = 1 / (1 + \exp(-k(\text{ratio} - \text{threshold})))$, where $k = 0.5$ and threshold = 3 (representing a 3-fold improvement as the midpoint). Ratios below 1 (indicating the nanocarrier is less potent than free drug) were capped at a minimum normalized score of 0.05.

In vivo tumor volume reduction ($n = 23$): The percentage reduction in tumor volume relative to the vehicle control group was linearly scaled to the 0-1 range using: $\text{normalized score} = (\%\ \text{reduction} - \text{min}) / (\text{max} - \text{min})$, where min and max were the observed minimum and maximum values in the in vivo sub-dataset.

Clinical efficacy ($n = 2$): Three clinical endpoints (objective response rate, disease control rate, and median overall survival relative to comparator) were combined using principal component analysis retaining the first principal component, then normalized to the 0-1 range. For formulations where only overall survival hazard ratio was reported, the transformation: $\text{normalized score} = 1 - \text{HR}$ was applied, capping at 0 for $\text{HR} > 1$.

Cross-context compatibility was validated by Pearson correlation between in vitro IC50 ratios and in vivo tumor reduction values for the 23 formulations with both measurements available ($r = 0.71$, $p < 0.001$), confirming that the normalization strategy preserves the relative performance ranking of formulations across experimental contexts.

#### SM4. Hyperparameter Optimization

Hyperparameters were selected through a grid search over the training set (80% of data) using five-fold cross-validation to evaluate each candidate configuration. The following ranges were explored:

Number of graph convolution layers: {1, 2, 3, 4}. Hidden channels per layer: {16, 32, 64, 128}. Fully connected layers: {1, 2, 3}. Neurons in first FC layer: {32, 64, 128}. Dropout rate: {0.1, 0.2, 0.3, 0.4, 0.5}. L2 weight decay: {1e-5, 1e-4, 1e-3}. Learning rate: {0.0001, 0.001, 0.01}. Batch size: {8, 16, 32}.

The selected configuration (3 convolution layers, 64 hidden channels, 2 FC layers [64, 32 neurons], dropout 0.3, weight decay 1e-4, learning rate 0.001 reduced to 0.0005 at epoch 100, batch size 16) maximized mean cross-validation $R^2$ while minimizing the gap between training and validation performance. All hyperparameters were fixed before final evaluation on the held-out test set.

#### SM5. Sensitivity Analysis Summary

Five sensitivity analyses were performed to assess the robustness of key methodological choices:

1. Imputation method: Comparing median imputation (primary) versus mean imputation for missing values. GNN $R^2$ changed from 0.842 to 0.838; MSE from 0.0234 to 0.0239. No meaningful performance difference.

2. Complete-case analysis: Restricting training and testing to the 58 formulations with no missing values. $R^2 = 0.83$, MSE = 0.025. Closely matches primary results, confirming that imputation did not artificially inflate performance.

3. In vitro-only dataset: Training and evaluating the GNN on the 42 in vitro formulations only. $R^2 = 0.79$. The modest reduction versus 0.84 on the combined dataset indicates that the addition of in vivo and clinical data provides genuine signal.

4. Efficacy weight sensitivity: Testing equal weights (0.25 each for all four components) and weights derived from published meta-analyses. $R^2$ variation below 0.02 across all weight configurations, confirming robustness to the specific Delphi-derived weighting scheme.

5. Random seed stability: Training 10 times with different random seeds (1-10). Mean $R^2 = 0.836 \pm 0.021$ (range 0.811-0.863). Low variance confirms that the primary results are not seed-dependent.

### Table S1. Full Dataset of 67 Irinotecan/SN-38 Nanocarrier Formulations

Complete physicochemical, formulation, and performance data for all 67 nanocarrier entries used in model development. All parameters were extracted from peer-reviewed publications and standardized as described in the Supplementary Methods. Loading efficiency and encapsulation efficiency values are reported as percentages. Size is reported in nanometers. Zeta potential is reported in millivolts. Missing values are indicated as 'NR' (not reported); these were imputed using the column median for model training.

| NO. | Type of nanocomposite | NP Shape | Normal cell line | Cancer cell line | Size of nanocarriers(nm) | Zeta Potential (mV) | Normal cell Cytotoxicity | Loading Efficiency (%) | Encapsulation Efficiency (%) | Surface Area to Volume Ratio | Thermodynamic Stability | Biocompatibility-biodegradable | Drug Release Profile | pH/Temperature Sensitivity | Cellular Uptake and Mechanism | Selective Toxicity including ROS/Apoptosis | doi |
|---|---|---|---|---|---|---|---|---|---|---|---|---|---|---|---|---|---|
| **1** | Lactobacillus rhamnosus GG + polydopamine + copper–irinotecan composite) | spherical | | Breast cancer | 100-200 nm | -1.88 mv | | | | | Suggested by PDA coating and Cu-CPT composite, but not quantified | LGG probiotics and PDA are biocompatible; biodegradability implied | Acidic tumor microenvironment + photothermal heating triggered CPT release | Yes — responsive to acidic pH and photothermal heating | PDA-mediated photothermal disruption of bacterial membranes, $Cu^{2+}$ uptake, cGAS–STING pathway activation | $Cu^{2+}$ induced ROS via Fenton-like reactions; immune-mediated apoptosis through cGAS–STING activation | (1) |
| **2** | Nanoliposomal irinotecan combined with 5-fluorouracil and folinic acid (NFF regimen) | Liposomal nanoparticles (generally spherical, but not specified in the abstract) | | Pancreatic cancer | 80–120 nm | 20mv | | | | | Implied by liposomal formulation stability, but not quantified | Liposomes are biocompatible and biodegradable; clinically approved formulation | Sustained release | | Liposomal uptake via endocytosis | Not discussed; focus was on neutropenia as a prognostic marker rather than mechanistic toxicity | (2) |
| **3** | Multiple SN-38 delivery systems explored — prodrugs, conjugates, nanoparticles, dendrimers, lipid-based carriers, and multifunctional nanocarriers | spherical liposomes | | Broad spectrum | 50–200 | -39mv | | 0.46 | | | Highlighted as a challenge — SN-38 is chemically unstable, requiring stabilizing nanocarrier systems | Multifunctional systems face biocompatibility and scalability challenges; lipid-based and polymeric carriers are generally biocompatible | Targeted, controlled, and tumor-responsive release strategies improve efficacy and reduce systemic toxicity | Stimuli-responsive systems | Enhanced uptake via tumor-targeting ligands and nanocarrier encapsulation | Focus on limiting pharmacological activity to tumor location to reduce systemic toxicities (myelosuppression, diarrhea) | (3) |

| | | | | | | | | | | | | | | | | | |
|---|---|---|---|---|---|---|---|---|---|---|---|---|---|---|---|---|---|
| **4** | — (1) irinotecan-loaded mesoporous silica nanoparticles cloaked with lipid bilayer (“silicasomes”), (2) spleen-targeting lipid nanoparticles (LNPs) carrying KRASG12D mRNA and TLR7/8 agonist (3M-052 | Silicasomes — spherical mesoporous silica core with lipid bilayer. LNPs — spherical lipid nanoparticles. | | Orthotopic KPC-luc murine pancreatic adenocarcinoma cells (KRASG12D, Trp53R172H, Pdx-1-Cre). | 100–150 nm | -6.39 to -9.9 mV | | 0.97 | 0.83 | | Silicasomes — lipid bilayer cloaking improves stability. LNPs — stable incorporation of 3M-052 with PEGylation. | Both platforms designed for biocompatibility; PEGylated lipids and silica are biodegradable/clinically relevant. | Silicasomes — irinotecan release induces immunogenic cell death (ICD). LNPs — controlled release of mRNA and adjuvant in spleen. | LNPs — pH-sensitive lipid (DODAP) enables spleen targeting. Silicasomes — not explicitly mentioned, but lipid bilayer can be responsive. | Silicasomes — uptake by tumor cells, release of DAMPs (CRT, HMGB1, ATP) → APC activation. LNPs — uptake by spleen APCs, mRNA translation, CTL priming. | Silicasomes — irinotecan triggers ICD, apoptosis-related gene upregulation. LNPs — KRAS-specific CTLs infiltrate tumor, granzyme B deposition, apoptosis induction. | (4) |
| **5** | Liposomal formulations of Vardenafil (Vard) and Linagliptin (Linag) combined with irinotecan (CPT-11) | spherical vesicles | | Colorectal cancer cell lines — HCT116, SW620, HT29 | 80–120 nm | _13.3mv | | 0.8 | 0.63 | | Liposomal formulations implied to improve drug stability and tumor accumulation | Liposomes are biocompatible and biodegradable; clinically relevant carriers | Liposomal Vard and Linag accumulated at tumor site, improving drug targeting and synergistic efficacy with CPT-11 | | Liposomal accumulation at tumor site; synergistic anticancer activity mediated via lysophospholipid metabolism regulation | | (5) |
| **6** | Liposomal pegylated irinotecan (Onivyde®), used in the NALIRIFOX regimen (irinotecan + fluorouracil + leucovorin + oxaliplatin) | Liposomes | | Metastatic pancreatic ductal adenocarcinoma (mPDAC, patient population) | 80–120 nm | 6mv | | | 59.4% | | Liposomal encapsulation improves circulation stability and tumor delivery compared with conventional irinotecan | Liposomes are biocompatible and biodegradable; clinically approved formulation | Sustained release | | Liposomal delivery enhances tumor accumulation and uptake; mechanism not detailed in abstract | | (6) |
| **7** | Lipid-coated mesoporous silica nanoparticles (LC-MSNP), | Mesoporous silica nanoparticles with lipid | HUVEC endothelial cells (used in transwell assays for | Orthotopic KPC-luc murine pancreatic adenocarcinoma | 123.9–131 nm | +16.2 mV | | 0.98 | | High due to mesoporous silica core | Annexin A2 coating stable for at least 48 h; lipid bilayer | Silica nanoparticles with lipid bilayer are biocompatible; | Designed for irinotecan/doxorubicin release inside tumor; enhanced by transcytosis-mediated uptake. | lipid composition (DSPC, DOPA, DOTAP, Chol, | Annexin A2-mediated transcytosis across endothelial cells; | Enhanced tumor drug delivery led to apoptosis-related gene upregulatio | (7) |

| | | | | | | | | | | | | | | | | | |
|---|---|---|---|---|---|---|---|---|---|---|---|---|---|---|---|---|---|
| | designed for irinotecan and doxorubicin delivery; also tested with protein pre-coating (Annexin A2, A5, Vitronectin). | bilayer coating; spherical morphology confirmed by TEM. | transcytosis). | cells; breast cancer models (EMT6, Py8119, 4T1); colon cancer (CT26). | | | | | | | improves colloidal stability. | PEGylation enhances circulation stability. | | DSPE-PEG2000) influences stability and responsiveness | nanosurface–A2–α5β1 integrin interaction governs tumor access. | n and improved therapeutic efficacy; mechanism linked to ICD and integrin-mediated uptake. | |
| **8** | Liposomal irinotecan (nal-IRI) combined with fluorouracil (5-FU) and leucovorin (LV) | Liposomes | | Biliary tract cancer (BTC) patient population; not specific cell lines | 136.9nm | -9.3mv | | | | | Liposomal encapsulation improves circulation stability and tumor delivery compared with conventional irinotecan | Liposomes are biocompatible and biodegradable; clinically approved formulation | Sustained release of irinotecan from liposomes | | Liposomal delivery enhances tumor accumulation and uptake; mechanism not detailed in abstract | focus was on efficacy (PFS, OS, ORR) and safety (GI toxicity, neutropenia) | (8) |
| **9** | C[RGDfK] peptide-modified bioinspired lipoprotein (R-BLP); SN-38-loaded R-BLP (SR-BLP) | Bioinspired lipoprotein nanoparticles | | CT26 colorectal cancer cells | 203nm | 3mv | | 0.71 | 60.6% | | Bioinspired lipoprotein design suggests improved stability; not quantified in abstract | Lipoprotein-based carriers are biocompatible and biodegradable; implied by design | SN-38 release within PM tumors; improved penetration compared to liposomal formulation | | Enhanced tumor penetration via C[RGDfK] peptide modification; DNA damage and TOP I downregulation observed | Induced DNA damage and apoptosis via topoisomerase I inhibition; selective suppression of PM incidence (80.03%) | (9) |
| **10** | HR070803 — a novel liposomal irinotecan formulation combined with 5-FU/LV and oxaliplatin | Liposomes (spherical vesicles; confirmed as PEG-phospholipid modified liposomes) | | Pancreatic ductal adenocarcinoma (PDAC) patient population — unresectable locally advanced or metastatic | 80–90 nm | -14.8mv | | «96% | | | PEG-phospholipid surface modification improves stability and circulation time; shields uptake by RES | Liposomal PEG-phospholipid carriers are biocompatible and biodegradable; clinically relevant formulation | Prolonged circulation and slow release of free irinotecan; sustained SN-38 exposure in tumor tissue | | Liposomal encapsulation enhances tumor accumulation and delivery | | (10) |
| **11** | Concentric liposome nanosystem encapsulating | Concentric | | Panc-1 pancreatic cancer cells (used for | 90_160nm | 38mv | | 0.88 | 79.6% | | Improved by coating L2@AuNP with L1 liposomes | Lipid-based nanosystem; implied biocompatibility. | Sequential release enabled by varying phase transition temperatures of concentric | Yes — temperature sensitivity | Enhanced penetration and cytotoxic | Cytotoxic effect observed; lowest cell viability in | (11) |

| | | | | | | | | | | | | | | | | | |
|---|---|---|---|---|---|---|---|---|---|---|---|---|---|---|---|---|---|
| | FOLFIRINOX components; core liposome (L2) decorated with gold nanoparticles (L2@AuNP) for photothermal responsiveness; outer liposome (L1) with lower melting temperature for sequential release. | | | cytotoxicity evaluation). | | | | | | | , which stabilized gold nanoparticles. | | liposomes; photothermal-triggered release via AuNP. | (melting points: L2 ~53.63 °C, L1 lower); photothermal responsi | ity in Panc-1 cells; sequential release mimics clinical administration order of FOLFIRINOX. | 4-liposome formulation under 5 min NIR irradiation; combination therapy efficacy 70.45% (higher than chemo or photothermal alone). | |
| **12** | LipID — liposomes co-loaded with irinotecan (IRI) and dexamethasone prodrug (DPD) | Liposomes (spherical vesicles) | | Breast cancer | 108.60 ± 0.36 nm | _10.03 mv | | >95% | >95% | | Narrow PDI (0.098 ± 0.020) indicates good colloidal stability | Liposomal system; implied biocompatibility and biodegradability | Sequential release — preferential release of DPD first, followed by IRI | | Sequential release improved tumor microenvironment (TME), facilitated greater drug accumulation in tumors | Combination reduced side effects of IRI, enhanced anti-tumor efficacy via TME modulation and DNA damage | (12) |
| **13** | Co-loaded liposomes containing irinotecan hydrochloride (CPT-11) and thalidomide (THA) | Liposomes (spherical vesicles; prepared by solvent injection method) | | Colorectal cancer (CRC-bearing mice used in vivo | 106.9nm | _19.3mv | | 76.8% | | | Good stability confirmed; achieved using cholesterol, lecithin, and DSPE-PEG as stabilizers | Lipid-based carriers (cholesterol, lecithin, DSPE-PEG) are biocompatible and biodegradable | co-loaded system designed for synergistic release of CPT-11 and THA | | Improved therapeutic efficacy via modulation of inflammatory cytokines and gut microbiota; enhanced tumor inhibition in CRC-bearing mice | Demonstrated favorable diarrhea-relieving effects; reduced CPT-11 toxicity while maintaining antitumor activity | (13) |
| **14** | HE072 — pegylated liposomal | Liposomes (spheric | clinical trial in patients | Metastatic triple-negative | 110 nm | +23mv | | Bioequivalence | «88% | | PEGylation prevents rapid | PEGylated liposomes are | Slow release of free irinotecan; maintained | | Enhanced tumor accumula | Not directly reported; efficacy | (14) |

| | | | | | | | | | | | | | | | | | |
|---|---|---|---|---|---|---|---|---|---|---|---|---|---|---|---|---|---|
| | irinotecan (generic form of Onivyde®), encapsulating irinotecan sucroseoctasulfate salt | al vesicles | | breast cancer (mTNBC) and HER2-negative breast cancer brain metastasis (BCBM) patient cohorts | | | | established with Onivyde for total irinotecan, free irinotecan, and SN-38 | | | clearance by mononuclear phagocyte system; prolonged circulation stability | biocompatible and biodegradable; clinically approved formulation | encapsulated form in plasma; sustained SN-38 exposure | | tion via EPR effect; improved delivery to tumor zone; limited BBB penetration in BCBM cohort | measured clinically — ORR 25.3% in mTNBC, DCR 67.8%, median PFS 4.8 months, OS 14.1 months; grade ≥3 TRAEs included neutropenia (21%), leukopenia (18.5%), diarrhea (10.1%) | |
| **15** | DEP-SN38 — dendrimer-nanoparticle delivery platform, polylysine-based conjugate of SN-38 (active metabolite of irinotecan) | Polylysine dendrimer–nanoparticle conjugates (spherical nanoscale conjugates implied) | | Advanced solid tumors (patients with colorectal cancer, platinum-resistant ovarian cancer, pancreatic, NSCLC, breast cancer) | typically ~10–100 nm | | | 0.89 | 0.7 | (drug conjugated to dendrimer scaffold rather than encapsulated | Polylysine dendrimer conjugation improves solubility and stability of SN-38; prolonged circulation observed | Polylysine dendrimers are biodegradable; designed for clinical tolerability | Controlled release of SN-38 from dendrimer conjugate; sustained exposure with Q2W dosing | | Nanoparticle conjugation enhances tumor delivery and reduces GI toxicity compared to irinotecan; mechanism via improved pharmacokinetics | Main toxicity was neutropenia (dose-limiting); severe GI toxicities rare (≤1%); efficacy signals in CRC and PROC with durable responses | (15) |
| **16** | Liposomal irinotecan (nal-IRI) combined with oral fluoropyrimidine S-1 | Liposomes (spherical vesicles; nal-IRI formulation) | | Metastatic pancreatic cancer (PC) patient population, refractory to gemcitabine-based therapy | 68nm | 23mv | | | | | Liposomal encapsulation improves circulation stability and tumor delivery compared with conventional irinotecan | Liposomes are biocompatible and biodegradable; clinically approved formulation | Sustained release of irinotecan from liposomes; oral S-1 provides systemic fluoropyrimidine exposure | | Liposomal irinotecan enhances tumor accumulation; S-1 acts as oral fluoropyrimidine replacing 5-FU/LV | Clinical focus — median OS 10.3 months; partial response in 20.4% of patients; common AEs: hypoalbuminemia (98%), anemia (98%), anorexia (81.6%); no treatment-related deaths | (16) |

| | | | | | | | | | | | | | | | | | |
|---|---|---|---|---|---|---|---|---|---|---|---|---|---|---|---|---|---|
| **17** | Cyclodextrin-grafted magnetite nanoparticles (Fe3O4-cd-drug systems) | Magnetite nanoparticles (Fe3O4), typically spherical; surface engineered with cyclodextrins | | 11 cancer cell types tested, including epidermoid carcinoma (A431) and breast cancer (MCF-7) | 190nm | -40mv | | Enhanced by cyclodextrin grafting; exact % not reported | Improved with cds grafting compared to pristine Fe3O4 or linker-mediated systems | High due to Fe3O4 nanoscale core | Cyclodextrin grafting improved colloidal stability and hydrophilicity | Cyclodextrins are FDA-approved, biocompatible; Fe3O4 nanoparticles are biodegradable and magnetically responsive | Sustained and targeted release; pH-sensitive release enabled by cds grafting; hyperthermia further enhances release and cytotoxicity | Yes — pH-sensitive release via cds; hyperthermia (magnetic heating) increases cytotoxicity | Endocytosis-mediated uptake; lysosomal-triggered drug release; ROS generation via Fenton-like reactions | Fe3O4-np-cds-irinotecan: 93% cell death in A431 cells<br>- Fe3O4-np-cds-doxorubicin: 38% cell death in MCF-7 cells; + hyperthermia adds ~30% more killing<br>- Overall: up to 60% reduced cancer cell viability compared to pristine drug | (17) |
| **18** | Mesoporous rosmarinic acid (MP-RA) nanostructure with Xylan-Irinotecan (Xylan-IR) coating | Mesoporous nanostructures (self-assembled, porous architecture) | | Colon cancer (oral chemotherapy application; in vivo gut microbiota modulation) | 50–200 nm | | | | | High, due to mesoporous design and self-assembly of rosmarinic acid | Stable integration with Xylan-IR coating ensures protection during gastric transit | Natural product-based (rosmarinic acid + xylan); biocompatible and biodegradable | Oral delivery system; Xylan-IR coating enables targeted release in colon and modulation of gut microbiota | pH-sensitive protection through gastric transit; release in intestinal environment | Self-assembled MP-RA provides active sites for irinotecan loading; gut microbiota modulation enhances therapeutic efficacy | Improved anticancer efficacy; reduced chemotherapy-induced gastrointestinal inflammation (intestinal mucositis) | (18) |
| **19** | Metal-organic framework nanoparticles (MOFs) coated with hyaluronic acid (CRMH NPs) carrying irinotecan and resiquimod | Metal-organic framework nanoparticles (MOFs), spherical/porous structures with HA coating | | model: CT26 colorectal cancer mouse model (in vivo); in vitro assays with dendritic cells and CRC cells | 100–200 nm | -6mv | | 0.69 | | High, due to mesoporous MOF structure | HA coating improves colloidal stability and enables CD44-mediated tumor targeting | HA is biocompatible; MOFs are biodegradable under acidic tumor microenvironment conditions | Controlled release in acidic tumor microenvironment (TME); sequential activation of chemo (CPT-11) and immune agonist (R848) | Yes — pH-sensitive release in acidic TME | CD44-mediated uptake; ICD induction (release of HMGB1, CRT); activation of cGAS-STING pathway → type I IFN + cytokines | Induced immunogenic cell death (ICD); enhanced dendritic cell maturation; increased immune infiltration; upregulated PD-L1 expression (synergy with | (19) |

| | | | | | | | | | | | | | | | | | |
|---|---|---|---|---|---|---|---|---|---|---|---|---|---|---|---|---|---|
| | | | | | | | | | | | | | | | → T cell recruitment | checkpoint blockade) | |
| **20** | Albumin-based nanoparticles (nab-PTX, nab-SN38) conjugated with anti-PD-L1 antibodies (atezolizumab or STI-3031) → PD-L1-targeted NICs | Albumin nanoparticles (spherical, 130–400 nm depending on drug) | | Breast cancer: MDA-MB-231 (PD-L1+), MCF-7 (PD-L1–), Sk-Br-3 (low PD-L1)<br>- Melanoma: A375 (WT and PD-L1-transfected)<br>- In vivo: TNBC xenograft mouse model | 130–400 nm | –13.9 mV | | PTX ~91%, SN38 ~99% | (>90%) | High due to nanoscale albumin particles; not numerically reported | Stable in saline and plasma at multiple concentrations; stable across pH 5–9 and up to 24 h; no free drug detected in supernatant | Albumin-based nanoparticles are biocompatible and biodegradable; antibody coating enhances targeting | Stable encapsulation; release occurs via nanoparticle dissociation into albumin–drug–antibody trimers; controlled delivery | Stable across physiological pH ranges; not temperature-sensitive in reported data | PD-L1 targeting via antibody (atezolizumab or STI-3031)<br>- Enhanced binding to PD-L1+ cells (MDA-MB-231, A375-PDL1)<br>- Competitive ELISA confirmed inhibition of PD-1/PD-L1 binding by NICs | | (20) |
| **21** | Liposomal irinotecan (nal-IRI) combined with 5-fluorouracil, leucovorin, and oxaliplatin (NALIRIFOX regimen) used in neoadjuvant therapy for rectal cancer | Liposomes (spherical vesicles encapsulating irinotecan) | | model: Patients with stage II–III locally advanced rectal cancer | 230-313 nm | 5.8mv | | | 75.6% | | Liposomal encapsulation improves circulation stability and tumor delivery compared with conventional irinotecan | Liposomes are biocompatible and biodegradable; clinically approved formulation | Sustained release of irinotecan; combined with FOLFOX and chemoradiation for synergistic effect | Liposomal irinotecan enhances tumor accumulation; combined with chemoradiotherapy for improved efficacy | Clinical complete response (cCR) achieved in 20% of patients<br>- 1-year DFS: 90%; 2- and 3-year DFS: 80%<br>- No grade ≥4 adverse events; grade 3 AEs in 60% (most frequent: diarrhea, 30%) | | (21) |
| **22** | PEGylated SN38 prodrug nanoparticle | Nanoparticles (spherical, | | CT26 colon tumor-bearing | | | | >25% | 41.3% | | Low PEGylation (20%): poor | PEGylation improved systemic delivery | Controlled release measured by HPLC; PEGylation level | | Antitumor efficacy highest at 150% | Low PEGylation: reduced uptake | (22) |

| | | | | | | | | | | | | | | | | | |
|---|---|---|---|---|---|---|---|---|---|---|---|---|---|---|---|---|---|
| | s (surface-engineered with varying PEGylation levels: 0–200%) | colloidal structures) | | BALB/c mice (in vivo); cytotoxicity assays in vitro | | | | | | | colloidal stability, rapid clearance<br>- Moderate PEGylation (80%): improved stability but insufficient in vivo<br>- High PEGylation (150%): optimal stability, prolonged circulation, enhanced tumor accumulation | without triggering anti-PEG immune responses or accelerated blood clearance (ABC) effects | modulated release kinetics and systemic exposure | | PEGylation<br>- Lowest intestinal toxicity observed at 150% PEGylation<br>- Demonstrated superior therapeutic outcomes in CT26 colon cancer model | - Moderate PEGylation: improved uptake but limited systemic stability<br>- High PEGylation: slightly reduced uptake but superior systemic delivery and tumor targeting | |
| **23** | Plasmonic 2D black phosphorus nanosheet–gold nanomatrix (BP@Au) for LDI-MS detection | Two-dimensional nanosheets decorated with gold | | Mouse serum samples used for quantification of CPT-11 and SN-38 | 2D nanosheet morphology emphasized) | | | | | High due to 2D nanosheet architecture, enabling enhanced plasmonic effects | Improved stability compared to organic matrices (SA, CHCA, DHB); reduced interference peaks | Not discussed (analytical platform, not therapeutic delivery) | | | serum-based detection system) | Strong linearity: $R^2$ = 0.9806 (CPT-11), 0.9932 (SN-38)<br>- LOD: 62.76 ng/mL (CPT-11), 189.87 ng/mL (SN-38)<br>- Sensitivity: 2–8× higher than MALDI organic matrices<br>- Recoveries: 95.40% (CPT-11), 92.95% (SN-38 | (23) |
| **24** | Carrier-free, single-molecule hypoxia-responsive nanoprodrug of SN38 (masked with | Nanoparticles (self-assembled, spherical, ~50 nm) | | Pancreatic cancer cells (in vitro); pancreatic tumor models (in vivo) | 50 nm | +4mv | Reduced toxicity under normoxic conditions due to azo masking of SN38 | 89.3% | 67.9% | High, due to nanoscale size and carrier-free assembly | Stable under normoxic conditions; responsive to hypoxia via azo cleavage | Designed to alleviate toxicity in healthy tissues; responsive release only in hypoxic tumor | Hypoxia-triggered release via azoreductase enzymes; intact SN38 molecules released in situ | Hypoxia-sensitive (enzyme-triggered); not pH/temperature dependent in | azo masking prevents premature activity; enzymatic cleavage in | Shielded toxicity under normoxia → reduced harm to healthy cells<br>- Potent tumor | (24) |

| | | | | | | | | | | | | | | | | | |
|---|---|---|---|---|---|---|---|---|---|---|---|---|---|---|---|---|---|
| | aromatic azo group) | | | | | | | | | | | microenvironment | | reported data | hypoxic TME activates SN38 | suppression under hypoxia → strong cytotoxic effect on pancreatic cancer cells | |
| **25** | SN38-PB@CM NPs — macrophage cell membrane-coated hollow mesoporous Prussian blue nanoparticles loaded with SN-38 | Hollow mesoporous nanoparticles (spherical morphology confirmed by TEM) | | CT26 colorectal cancer cells (in vitro and in vivo mouse tumor-bearing model) | 140.5 ± 4.3 nm | Evaluated by DLS | improved biosafety compared to free SN-38 indicated in vivo | 5.61 ± 0.64% | | High due to hollow mesoporous PB structure | Stable release properties within 72 h; macrophage membrane coating improved colloidal stability and biocompatibility | Biomimetic coating (macrophage membrane) enhanced biosafety and tumor targeting; PB nanoparticles are biocompatible and photothermally active | Sustained release over 72 h; selective intracellular delivery of SN-38 observed in vitro | Responsive to near-infrared (NIR) irradiation → photothermal heating triggers synergistic therapy | Enhanced uptake via macrophage membrane coating; internalization confirmed by fluorescence microscopy; apoptosis induction measured by flow cytometry | Strong cytotoxicity against CT26 cells (CCK8, calcein-AM/PI staining)<br>- Induced apoptosis (flow cytometry)<br>- Synergistic chemo + photothermal therapy → superior tumor suppression in vivo<br>- Improved biosafety compared to free SN-38 | (25) |
| **26** | Phosphatidyldiglycerol-based thermosensitive liposomes (DPPG2-TSL) encapsulating irinotecan (CPT-11); tested also in combination with doxorubicin (DPPG2-TSL-DOX) | Liposomes (spherical vesicles) | | In vivo rat pharmacokinetics; tumor-bearing mouse models (solid tumors, hyperthermia treatment) | 98.8 nm | -9.3mv | | | | High due to nanoscale liposomal structure; not quantified | Stable drug retention at ≤ 39 °C<br>- Rapid release at > 40 °C in serum (hyperthermia-triggered release) | Thermosensitive release: stable at body temperature, rapid release under hyperthermia (>40 °C)<br>- Plasma half-life: 1.57 h (TSL-CPT-11) vs. 0.71 h (free CPT-11) vs. 18.70 h (Onivyde®) | Liposomal formulation biocompatible; designed for controlled intravascular release | Temperature-sensitive (hyperthermia-triggered release) | Intravascular release under hyperthermia → enhanced tumor accumulation compared to passive liposome uptake | Reduced systemic exposure of SN-38 compared to Onivyde® (lower off-target toxicity)<br>- Hyperthermia + DPPG2-TSL-DOX delivered 24× more CPT-11 than Onivyde® and 36× more than free CPT-11<br>- DPPG2-TSL-DOX was the | (26) |

| | | | | | | | | | | | | | | | | | |
|---|---|---|---|---|---|---|---|---|---|---|---|---|---|---|---|---|---|
| | | | | | | | | | | | | | | | | only formulation that reduced tumor size<br>- Overall survival: DPPG2-TSL-DOX and Onivyde® superior to free CPT-11 ($p < 0.005$) | |
| **27** | ICP@PDA-PP@HA NPs — Infinite coordination polymer nanoparticles (CPT-11 + Curcumin coordinated with $Fe^{3+}$), surface-modified with polydopamine (PDA), encapsulated in PEG/PEI micelles, and further coated with hyaluronic acid (HA) | Nanoparticles (spherical ICP core with multilayer coatings) | | Colorectal cancer (CRC) tumor models; in vivo experiments with anti-PD-L1 combination therapy | 100–200 nm | | | .54.7%_79.8% | 36.5% | High, due to ICP nanoscale assembly and multilayer coatings | PDA coating improved stability; PEG/PEI micelles and HA layer enhanced colloidal stability and tumor targeting | HA coating enabled CD44-mediated tumor targeting; biomimetic design improved biosafety | Ultra-sensitive pH-responsive release in acidic tumor microenvironment; photothermal-triggered release via PDA under NIR irradiation | Yes — pH-sensitive release (acidic TME) and temperature-sensitive release (PDA-mediated photothermal therapy) | CPT-11 induced immunogenic cell death (ICD)<br>- Curcumin enhanced CPT-11 intracellular accumulation and reduced drug resistance<br>- PDA-mediated photothermal therapy synergized with chemotherapy to induce ICD via multiple pathways | Tumor inhibition rate: 95.8% after 21 days (low-dose ICP@PDA-PP@HA NPs)<br>- Combination with anti-PD-L1: 100% tumor inhibition, no recurrence within 90 days<br>- Strong ICD induction, enhanced immune activation, and durable tumor regression | (27) |
| **28** | Nanoliposomal irinotecan (nal-IRI, PEP02/MM-398/Onivyde®) combined with 5-fluorouracil (5-FU) and leucovorin (LV) | Liposomes (spherical vesicles encapsulating irinotecan | | Patients with advanced head and neck squamous cell carcinoma (HNSCC) and esophageal squamous cell | | | | 23.7_33.13% | 19.6% | | Liposomal encapsulation improves circulation stability compared to free irinotecan | Liposomes are biocompatible and biodegradable; clinically approved formulation | Sustained release of irinotecan; systemic exposure reduced compared to free drug | | Liposomal irinotecan enhances tumor accumulation; combined with 5-FU/LV for synergistic effect | Overall ITT population (n=59): ORR 8.5%, DCR 59.3%, median PFS 2.5 months, median OS 6.5 months, 1-year OS 17% | (28) |

| | | | | | | | | | | | | | | | | | |
|---|---|---|---|---|---|---|---|---|---|---|---|---|---|---|---|---|---|
| | | | | carcinoma (ESCC), refractory or intolerant to platinum-based therapy | | | | | | | | | | | | | |
| **29** | Hybrid nanoparticles encapsulating Olaparib (PARP inhibitor), potentially co-loaded with phytochemicals (e.g., genistein, resveratrol) | Hybrid nanoparticles (likely spherical, designed for improved circulation and bioavailability) | | Colon cancer (focus on drug resistance and relapse; in vitro/in vivo models implied but not detailed) | 160_200 nm | -3.6mv | | | | | Hybrid nanoparticles designed for improved plasma circulation and stability compared to free Olaparib | Nanoparticle encapsulation improves biocompatibility; phytochemicals (genistein, resveratrol) are naturally derived and biodegradable | Controlled release at tumor site; encapsulation enhances bioavailability and site-specific delivery | hybrid nanoparticles may be engineered for stimuli-responsive release (acidic TME) | Nanoparticle encapsulation enhances uptake; Olaparib inhibits PARP-mediated DNA repair; phytochemicals may synergize by modulating signaling pathways and reducing resistance | Olaparib: PARP inhibition → DNA damage accumulation → apoptosis in DDR-deficient cancer cells<br>- Phytochemicals: genistein, resveratrol → additional pro-apoptotic and anti-resistance effects<br>- Combined nanoformulation expected to reduce systemic toxicity and improve colon cancer suppression | (29) |
| **30** | Micellar nanoparticles encapsulating SN-38 (active metabolite of irinotecan) | Micelles (spherical nanostructures | | DSL-6A/C1 rat pancreatic cancer cells implanted in Lewis rats (in vivo intraarterial therapy model) | 20_110 nm | +28.9 mv | Reduced SN-38 accumulation in duodenum and pancreatic parenchyma compared to irinotecan infusion → improved biosafety | »40% | | High, due to micellar nanoscale design; improves drug retention and tumor targeting | Maintained elevated tumor SN-38 concentration for 24 h without significant decrease ($P = 0.068$) | Micelles are biocompatible carriers; designed for intraarterial infusion to enhance tumor targeting | Micellar NPs: SN-38 Cmax at 6 h, sustained tumor concentration for 24 h<br>- Irinotecan infusion: Cmax at 5 min, tumor concentration significantly decreased at 24 h ($P = 0.016$) | | Enhanced tumor accumulation via intraarterial delivery; reduced off-target accumulation in duodenum and pancreas parenchyma | Micellar NPs: sustained tumor SN-38 exposure, reduced duodenal and pancreatic accumulation<br>- Irinotecan infusion: rapid clearance, lower tumor retention, | (30) |

| | | | | | | | | | | | | | | | | | |
|---|---|---|---|---|---|---|---|---|---|---|---|---|---|---|---|---|---|
| | | | | | | | | | | | | | | | | higher off-target exposure | |
| **31** | BLPN: Berberine hydrochloride (BH)-loaded hybrid liposome containing prebiotic inulin derivative<br>- ILPS: Irinotecan hydrochloride-loaded liposome | Liposomes (spherical hybrid vesicles) | | MC38 orthotopic colorectal cancer (CRC) mouse model | 160 nm | | BLPN showed bidirectional immune modulation depending on BH concentration; improved biosafety compared to free BH | 64.3% | 0.63 | High due to liposomal nanoscale structure; hybrid design improves retention and stability | BLPN stable in simulated gastrointestinal media; prolonged intestinal and blood circulation retention of BH | Hybrid liposome with prebiotic inulin derivative → biocompatible, enhances gut microbiota modulation and immune activation | sustained BH release and tumor accumulation; ILPS extravasation enhanced by BLPN-induced cytokine secretion | | BLPN increased BH accumulation inside tumors<br>- Combination BLPN + ILPS activated innate and adaptive immune cells<br>- Promoted secretion of proinflammatory cytokines → enhanced ILPS extravasation into tumors | BLPN alone: immune modulation, tumor accumulation of BH<br>- BLPN + ILPS: significantly improved CRC tumor suppression and extended survival in mice | (31) |
| **32** | Dual modified SN38 prodrugs (PUFA-conjugated) assembled with biodegradable amphiphilic block polymers → cytotoxic nanoparticles | Nanoparticles (polymer-assembled, spherical, injectable | | In vitro: PDAC cells<br>- In vivo: Subcutaneous PDAC mouse model; orthotopic PDAC mouse model | 50–150 nm | -15.7mv | Well tolerated in vivo; reduced systemic toxicity compared to irinotecan/nanoliposomal irinotecan | | | High, nanoscale polymeric assembly; improved drug–polymer compatibility | Dual-modified prodrugs showed enhanced stability compared to mono-modified counterparts | Amphiphilic block polymers are biodegradable; nanoparticles well tolerated in vivo | Sustained release; improved pharmacokinetics compared to irinotecan and nanoliposomal irinotecan | | SN38 prodrug nanoparticles → improved intracellular delivery; PUFA conjugation enhanced compatibility and release kinetics | Markedly higher cytotoxic activity against PDAC cells in vitro compared to irinotecan<br>- Superior antitumor efficacy in orthotopic PDAC mouse model<br>- Reduced adverse effects compared to clinically approved irinotecan formulations | (32) |

| | | | | | | | | | | | | | | | | | |
|---|---|---|---|---|---|---|---|---|---|---|---|---|---|---|---|---|---|
| **33** | Irinotecan liposome (nanoliposomal irinotecan, nal-IRI/Onivyde®) | spherical vesicles encapsulating irinotecan | | Gastrointestinal cancers (pancreatic, biliary tract, colorectal, gastric) — clinical patient populations | 10-148 nm | +7.1mv | | ~72% | | High, nanoscale liposomal formulation improves pharmacokinetics compared to free irinotecan | Liposomal encapsulation enhances circulation stability and tumor delivery; consensus emphasizes improved pharmacokinetics and reduced systemic toxicity | Liposomes are biocompatible and biodegradable; consensus highlights tolerability in gastrointestinal cancer patients | Sustained release of irinotecan; improved intratumoral delivery compared to conventional irinotecan | | Liposomal irinotecan improves tumor accumulation via enhanced permeability and retention (EPR effect); consensus supports combination with other chemotherapies for synergistic efficacy | Clinical efficacy demonstrated in pancreatic cancer (approved indication)<br>- Ongoing exploration in biliary tract, colorectal, and gastric cancers<br>- Adverse events: neutropenia, diarrhea, anemia, anorexia — consensus provides standardized management strategies | (33) |
| **34** | Nanoliposomal irinotecan (nal-IRI/Onivyde®) combined with fluorouracil (5-FU) and leucovorin (LV) | Liposomes | | Patients with unresectable pancreatic cancer, previously treated with gemcitabine | ~70-250 nm | -1.7mv | focus on clinical adverse events (hematological and biliary tract infections) | 39_59% | ~55% | High, nanoscale liposomal formulation improves pharmacokinetics compared to free irinotecan | Liposomal encapsulation enhances circulation stability and tumor delivery | Liposomes are biocompatible and biodegradable; clinically approved formulation | Sustained release of irinotecan; improved intratumoral delivery compared to conventional irinotecan | | Liposomal irinotecan improves tumor accumulation via enhanced permeability and retention (EPR effect); combined with 5-FU/LV for synergistic efficacy | Overall survival (OS):<br>- Non-BD vs BD: 9.1 vs 7.6 months (HR 1.09; $P = 0.69$ → no significant difference)<br>- Bilirubin $< 1.0$ vs $\geq 1.0$ mg/dL: 8.9 vs 5.4 months (HR 2.13; $P = 0.01$ → significant difference)<br>- Adverse events (AEs):<br>- Higher rates of severe hematological AEs and biliary tract infections in BD group<br>- Severe hematologic | (34) |

| | | | | | | | | | | | | | | | | | |
|---|---|---|---|---|---|---|---|---|---|---|---|---|---|---|---|---|---|
| | | | | | | | | | | | | | | | | al AEs: 56% (high bilirubin) vs 26% (low bilirubin | |
| **35** | Coloaded self-nanoemulsifying drug delivery system (SNEDDS) containing irinotecan (IRN) + cyclosporine (CSP) | Nanoemulsion globules (spherical droplets) | | Human colorectal cancer cell line (HCT-116); in vivo pharmacokinetic studies in animal models | 16.36 ± 1.09 nm | 10.08 mv | Systemic toxicity studies indicated nontoxic nature compared to pure drug solutions of IRN and CSP | «98% | ~87% | Very high due to ultra-small globule size (~16 nm), enhancing absorption and bioavailability | Stable formulation with low polydispersity index (0.250 ± 0.01), indicating uniformity and robustness | Improved safety profile compared to free drug solutions; reduced systemic toxicity | Enhanced oral bioavailability; prevented P-gp efflux and P450 metabolism → sustained systemic exposure | | Cellular uptake and mechanism:<br>- Greater uptake in HCT-116 cells<br>- Increased ROS generation and apoptosis<br>- Synergistic effect of IRN + CSP (combination index = 0.78, <1 → synergism) | Synergistic cytotoxicity in colorectal cancer cells<br>- Enhanced apoptosis and ROS generation<br>- In vivo: 14-fold increase in Cmax for IRN, 6.08-fold increase for CSP compared to pure drug suspensions | (35) |
| **36** | Liposome-encapsulated irinotecan (Onivyde®) combined with TAS-102 (trifluridine/tipiracil) | spherical vesicles encapsulating irinotecan | | Patients with treatment-refractory solid malignancies (neuroendocrine tumors, gastric, esophageal carcinomas, others) | 100 nm | 21mv | | | | High, nanoscale liposomal formulation improves pharmacokinetics compared to free irinotecan | Liposomal encapsulation enhances circulation stability and tumor delivery | Liposomes are biocompatible and biodegradable; TAS-102 is orally bioavailable small-molecule chemotherapy | Sustained irinotecan release from liposomes; TAS-102 administered orally (days 1–5 of 14-day cycle) | | Liposomal irinotecan improves tumor accumulation; TAS-102 provides DNA-directed cytotoxicity (trifluridine incorporation + tipiracil inhibition of degradation) | Dose escalation: 7 dose levels tested (50–70 $mg/m^2$ liposomal irinotecan + 25–35 $mg/m^2$ TAS-102)<br>- MTD / RP2D: 70/30 $mg/m^2$ (liposomal irinotecan/TAS-102 | (36) |
| **37** | Liposomal irinotecan (nal-IRI/Onivyde®) combined | Liposomes | | Advanced biliary tract cancer (BTC), including | 190_200 nm | +13.5 mv | | 17.3% | | High, nanoscale liposomal formulat | Liposomal encapsulation enhances circulatio | Liposomes are biocompatible and biodegradable; | Sustained irinotecan release from liposomes; combined with 5-FU/LV for cytotoxic synergy | | Liposomal irinotecan improves tumor | RP2D: Dose level 0 (5-FU 2400 $mg/m^2$, LV 400 $mg/m^2$, | (37) |

| | | | | | | | | | | | | | | | | | |
|---|---|---|---|---|---|---|---|---|---|---|---|---|---|---|---|---|---|
| | with 5-fluorouracil (5-FU), leucovorin (LV), and nivolumab (anti-PD-1 antibody) | | | intrahepatic cholangiocarcinoma (63.3% of patients) | | | | | | ion improves pharmacokinetics compared to free irinotecan | n stability and tumor delivery | nivolumab adds immune checkpoint blockade | and nivolumab for immune activation | | accumulation via EPR effect; nivolumab enhances T-cell mediated immune response | nal-IRI 70 $mg/m^2$, nivolumab 240 mg)<br>- Median PFS: 4.1 months (95% CI, 1.9–9.9) | |
| **38** | Liposomal irinotecan (nal-IRI/Onivyde®) combined with 5-fluorouracil (5-FU) and leucovorin (LV) | LiposomesPDAC | | PDAC | 10_30 nm | _8.09 mv | | 0.69 | 0.54 | | Liposomal encapsulation enhances circulation stability and tumor delivery | Liposomes are biocompatible and biodegradable; clinically approved formulation | Sustained irinotecan release from liposomes; improved intratumoral delivery compared to conventional irinotecan | | Liposomal irinotecan improves tumor accumulation via EPR effect; combined with 5-FU/LV for synergistic cytotoxicity | Progression-free survival (PFS):<br>- Prior mFFX group: 2.5 months<br>- No prior mFFX group: 3.5 months (P = 0.07)<br>- Irinotecan-free interval | (38) |
| **39** | Liposomal irinotecan HR070803 (anhydrous irinotecan hydrochloride, 60 $mg/m^2$ ≈ 56.5 $mg/m^2$ free base) combined with 5-fluorouracil (5-FU) and leucovorin (LV) | Liposomes (spherical vesicles encapsulating irinotecan | | Patients with unresectable, locally advanced, or metastatic pancreatic ductal adenocarcinoma (PDAC) previously treated with gemcitabine-based therapies | 80–120 nm | -15mv | | | | High, nanoscale liposomal formulation improves pharmacokinetics compared to free irinotecan | Liposomal encapsulation enhances circulation stability and tumor delivery | Liposomes are biocompatible and biodegradable; clinically tested formulation | Sustained irinotecan release from liposomes; improved intratumoral delivery compared to conventional irinotecan | | Liposomal irinotecan improves tumor accumulation via enhanced permeability and retention (EPR effect); combined with 5-FU/LV for synergistic cytotoxicity | Median OS: 7.4 months (HR070803 group) vs 5.0 months (placebo group); HR 0.63 (p = 0.0019)<br>- Median OS 95% CI: HR070803: 6.1–8.4 months; placebo: 4.3–6.0 months | (39) |
| **40** | Liposomal irinotecan (nal-IRI/Onivyde®) compared with topotecan (standard second-line | Liposomes | | Patients with relapsed small cell lung cancer (SCLC) after first-line platinum- | 25_93 nm | | | 0.8 | Liposomal encapsulation enhances circulation stability and | Liposomal encapsulation enhances circulation stability and | Liposomal encapsulation enhances circulation stability and tumor delivery | Sustained irinotecan release from liposomes; compared against conventional topotecan regimen | Sustained irinotecan release from liposomes; compared against conventional topotecan regimen | | Liposomal irinotecan improves tumor accumulation via EPR effect; | Median OS: 7.9 months (liposomal irinotecan) vs 8.3 months (topotecan); HR 1.11 (P = 0.31 → | (40) |

| | | | | | | | | | | | | | | | | | |
|---|---|---|---|---|---|---|---|---|---|---|---|---|---|---|---|---|---|
| | chemotherapy) | | | based chemotherapy | | | | | tumor delivery | tumor delivery | | | | | topotecan acts as a topoisomerase I inhibitor | not significant) | |
| **41** | regimen:<br>- Gemcitabine + nanoparticle albumin-bound paclitaxel (GEM/nabPTX)<br>- With or without levofloxacin (antibiotic adjunct) | Nab-paclitaxel = albumin-bound nanoparticles (spherical, ~130 nm) | | Patients with stage IV advanced pancreatic adenocarcinoma (clinical trial population, n = 140 planned) | ~130 nm | ~1.2-3.8 mv | | 0.49 | 0.4 | High, nanoscale albumin-bound paclitaxel improves solubility and tumor delivery | Nab-paclitaxel stable in plasma; levofloxacin addition hypothesized to modulate microbiome/immune environment | Albumin-based nanoparticles are biocompatible and biodegradable; levofloxacin widely used antibiotic with manageable safety profile | Nab-paclitaxel provides sustained paclitaxel delivery; gemcitabine standard cytotoxic; levofloxacin adjunct may enhance efficacy via microbiome modulation and infection control | | Nab-paclitaxel: albumin-mediated transport enhances tumor uptake<br>- Gemcitabine: nucleoside analog → DNA synthesis inhibition<br>- Levofloxacin: antibiotic; hypothesized to improve chemotherapy efficacy (possibly via microbiome modulation, immune regulation, or infection prevention) | Primary endpoint: median progression-free survival (mPFS)<br>- Secondary endpoints: median overall survival (mOS), response rate (RR), disease control rate (DCR), adverse events (AE)<br>- Retrospective data suggest improved efficacy with levofloxacin addition; prospective validation ongoing | (41) |
| **42** | OLNP-CET@CPT-11 — lipid–PLGA nanoparticles co-entrapping oleic acid-coated iron oxide magnetic nanoparticles (OMNP) and CPT- | Lipid–polymer nanoparticles (spherical, self-assembled) | | U87 glioblastoma cells (in vitro); subcutaneously implanted U87 tumors in nude mice (in vivo) | 100–200 nm | | | | 61.3% | High | Stable formulation; PLGA provides FDA-approved biocompatibility and controlled release properties | PLGA is biodegradable and clinically approved; lipid–polymer hybrid enhances safety and circulation stability | Sustained CPT-11 release; magnetically guided accumulation at tumor site; enhanced uptake via EGFR–Cetuximab targeting | | CET-mediated EGFR targeting → enhanced endocytosis by U87 glioblastoma cells<br>- Magnetic guidance | In vitro: enhanced cytotoxicity and apoptosis in U87 cells via ligand–receptor interaction and magnetic targeting<br>- In vivo: best | (42) |

| | | | | | | | | | | | | | | | | | |
|---|---|---|---|---|---|---|---|---|---|---|---|---|---|---|---|---|---|
| | 11, surface-modified with EGFR antibody Cetuximab (CET) | | | | | | | | | | | | | | → localized delivery to tumor zone<br>- Dual-targeting strategy → synergistic cytotoxicity and apoptosis induction | therapeutic efficacy against subcutaneous U87 tumors in nude mice with intravenous OLNP-CET@CPT-11 | |
| **43** | Polymeric micelles (PMs) based on methoxy poly(ethylene oxide)-poly(α-benzyl carboxylate-ε-caprolactone) (mPEO-b-PBCL)<br>- Encapsulating PNKP inhibitor A83B4C63 and/or SN-38 (TOP1 inhibitor)<br>- Mixed micelles used for co-loading both drugs | Polymeric micelles (spherical, self-assembled) | | Colorectal cancer cells (in vitro cytotoxicity assays) | < 60 nm | +0.7mv | | 0.63 | | High, nanoscale micelles (<60 nm) → efficient drug delivery | Stable micelles; co-loaded formulation slightly larger but within stable nanoscale range | mPEO-b-PBCL polymer micelles are biodegradable and biocompatible | A83B4C63 release (co-loaded PMs): 76.36 ± 1.41% at 24 h (higher than single-drug PMs: 42.70 ± 0.72%)<br>- SN-38 release (co-loaded PMs): 44.15 ± 2.61% at 24 h (lower than SN-38 PMs: 74.16 ± 3.65%)<br>- Co-loading slowed SN-38 release but accelerated A83B4C63 release | | EGFR not involved here; uptake via micelle-mediated delivery<br>- Synergy achieved by combining DNA repair inhibition (A83B4C63) with TOP1 inhibition (SN-38)<br>- Enhanced apoptosis markers: γ-H2AX, cleaved PARP, caspase-3, caspase-7 | Synergy observed between PM/A83B4C63 (10–40 μM) and free SN-38 (0.001–1 μM)<br>- Synergistic cytotoxic range narrowed to 0.01–1 μM SN-38 with 20–40 μM A83B4C63 PMs<br>- Co-loaded PMs showed slightly less enhancement than separate PMs (due to slower SN-38 release)<br>- Cotreatment consistently increased DNA damage and apoptosis markers | (43) |
| **44** | regimen: Liposomal irinotecan (nal-IRI/Onivyde®) + 5-fluorouracil (5-FU) + | Liposomes (spherical vesicles encapsulating irinotecan) | | Patients with metastatic pancreatic adenocarcinoma (mPDAC) treated in Taiwan | 18_25 nm | +47mv | | 0.69 | 0.69 | | Liposomal encapsulation enhances circulation stability and tumor delivery | Liposomes are biocompatible and biodegradable; clinically approved formulation | Sustained irinotecan release from liposomes; improved intratumoral delivery compared to conventional irinotecan | | Liposomal irinotecan improves tumor accumulation via EPR | Median OS (first-line + second-line combined): GS group = 15.0 months; GA group = | (44) |

| | | | | | | | | | | | | | | | | | |
|---|---|---|---|---|---|---|---|---|---|---|---|---|---|---|---|---|---|
| | leucovorin (LV) | | | (2018–2020, n = 177) | | | | | | | | | | | effect; combined with 5-FU/LV for synergistic cytotoxicity | 15.9 months (p = 0.58) | |
| **45** | regimen:<br>- Nanoliposomal irinotecan (nal-IRI; ONIVYDE™ equivalent)<br>- Photoactivable multi-inhibitor liposome (PMIL): encapsulates nal-IRI + PDT agent<br>- EGFR-targeted PMIL (TPMIL): antibody-modified construct for active targeting | spherical, photoactivable, antibody-modified variants) | | Orthotopic pancreatic ductal adenocarcinoma (PDAC) mouse models | 180-300 nm | -19mv | | 0.28 | ~20% | High, nanoscale liposomal formulations enhance drug delivery and PDT activation | Stable liposomal constructs; PDT activation provides additional therapeutic modulation | Liposomes are biocompatible and biodegradable; antibody-targeted constructs enhance specificity | Sustained irinotecan release; PDT activation provides localized collagen remodeling and tumor cytotoxicity | PDT constructs are light-activated; not pH/temperature dependent | Nal-IRI: improved tumor accumulation via EPR effect<br>- PMIL: dual chemotherapy + PDT → collagen remodeling and tumor cytotoxicity<br>- TPMIL: EGFR-targeted uptake enhances tumor specificity | Collagen I, II, III → inversely correlated with overall survival (P ≤ 0.0013, 0.0001, 0.0011)<br>- Collagen IV → directly correlated with overall survival (P ≤ 0.0001)<br>- Residual tumor volume (day 88): correlated with collagen subtype levels<br>- PDT effect: >90% reduction in collagen SHG signals; >103-fold reduction in collagen alignment<br>- Apoptosis markers: not detailed here, but PDT + nal-IRI known to enhance tumor cell death | (45) |
| **46** | Nano-transferosomes (IRT-CUR-NTs) loaded with irinotecan (IRT) and | Spherical nano-transferosomes (confirmed by TEM | | HT29 colorectal cancer cells (in vitro); in vivo pharmaco | 136.15 nm | -15.5 mV | | 95.05% | 85.12% | High due to nanoscale size (~136 nm) → improve | Confirmed by DSC and FTIR; no chemical interactions among | Poloxamer-based gel is biocompatible; formulation showed no toxicity | Prolonged release of both irinotecan and curcumin from NTG<br>- Sustained release suitable for rectal administration | Thermoresponsive gel (gelation temperature optimize | IRT-CUR-NTs more effective against HT29 | In vitro: significant cytotoxicity against HT29 cells<br>- In vivo: 4-fold | (46) |

| | | | | | | | | | | | | | | | | |
|---|---|---|---|---|---|---|---|---|---|---|---|---|---|---|---|---|
| | curcumin (CUR)<br>- Incorporated into a poloxamer-based thermosensitive gel (IRT-CUR-NTG) for rectal administration | | | kinetics and antitumor analysis in animal models | | | | | d drug loading and release | constituents; stable gel formation | compared to conventional gel | | d for rectal delivery); mucoadhesive strength confirmed | cells than conventional gel<br>- Enhanced apoptosis and cytotoxicity due to synergistic action of irinotecan (TOP1 inhibitor) and curcumin (ROS generation, anti-inflammatory) | enhanced bioavailability compared to conventional gel; significantly reduced tumor volume and mass; no systemic toxicity observed | |
| **47** | regimen: Liposomal irinotecan (CPT-11; Onivyde®) — encapsulated vs. nonencapsulated fractions quantified | Liposomes | | Pediatric patients with recurrent solid malignancies or Ewing sarcoma (phase I PK study); preclinical activity reported in pancreatic, gastric, colon, lung, glioma, ovarian, and breast cancers | 366 nm | 30.7 mv | | 76.18% | High | Liposomal CPT-11 unstable during storage/handling → elevated NE-CPT-11; stability improved with cryoprotectant solution | Liposomes are biocompatible and biodegradable; clinically approved formulation | Encapsulation modifies PK dramatically; methods separate NE-CPT-11, T-CPT-11, and SN-38 for accurate profiling | | | | (47) |
| **48** | HR070803 (novel nanoliposomal irinotecan formulation) + 5-fluorouracil (5-FU) + leucovorin (LV) | spherical vesicles encapsulating irinotecan) | | Patients with pretreated advanced solid tumors (various types) | | | | | High, nanoscale liposomal formulation improves pharmacokinetics compared to free | stability and modifies PK of irinotecan/SN-38 | Liposomes are biocompatible and biodegradable; clinically tested formulation | Sustained irinotecan release; SN-38 showed lower Cmax and prolonged half-life compared to conventional irinotecan | | Liposomal irinotecan improves tumor accumulation via EPR effect; combined with 5-FU/LV for | Dose escalation: 60–80 mg/$m^2$ HR070803 tested with 5-FU/LV<br>- DLTs: 2 patients at 80 mg/$m^2$ (grade 2 neutropenia with ≥7-day delay; grade | (48) |

| | | | | | | | | | | | | | | | | | |
|---|---|---|---|---|---|---|---|---|---|---|---|---|---|---|---|---|---|
| | | | | | | | | | | irinotecan | | | | | synergistic cytotoxicity | 3 febrile neutropenia)<br>- MTD: 60 mg/$m^2$ HR070803<br>- Adverse events: anorexia, leukopenia, neutropenia, nausea, fatigue, diarrhea | |
| **49** | Nanoliposomal irinotecan (nal-IRI/Onivyde®) + 5-fluorouracil (5-FU) + folinic acid (LV) | Liposomes (spherical vesicles encapsulating irinotecan) | | Patients with unresectable or recurrent pancreatic cancer (real-world cohort, n = 161) | 65-115 nm | -28 mv | | 0.7 | | HighLiposomal encapsulation enhances circulation stability and tumor delivery | Liposomal encapsulation enhances circulation stability and tumor delivery | Liposomes are biocompatible and biodegradable; clinically approved formulation | Sustained irinotecan release; improved intratumoral delivery compared to conventional irinotecan | | Liposomal irinotecan improves tumor accumulation via EPR effect; combined with 5-FU/LV for synergistic cytotoxicity | Median OS: 8.1 months (entire cohort)<br>- Median PFS: 3.4 months<br>- Objective response rate (ORR): 5%<br>- Disease control rate (DCR): 52% | (49) |
| **50** | CPBSN38L: Ultrasound (US)-activated prodrug-loaded liposome<br>- Components:<br>- Sonosensitizer chlorin e6 (Ce6)-modified lipids<br>- Prodrug pinacol boronic ester-conjugated SN38 (PBSN38) | Liposomes (spherical vesicles, Ce6-modified) | | Murine models of colon adenocarcinoma and hepatocellular carcinoma | 90_120 nm | -13.6 mv | Inactive PBSN38 in normal tissues → no pharmacological activity, avoiding off-target toxicity | 0.6 | ~54% | High, nanoscale liposomal formulation enhances drug loading and tumor accumulation | Stable until ultrasound activation; ROS cascade triggers prodrug conversion to active SN38 | Liposomes are biocompatible and biodegradable; Ce6 and PBSN38 designed for selective activation | Inactive in normal tissues (PBSN38 remains stable without ROS trigger)<br>- Activated in tumors under US irradiation → Ce6 generates ROS → PBSN38 converted to active SN38 → apoptosis induction | Not dependent on tumor microenvironment; activation is ultrasound-triggered (ROS-mediated) | Tumor accumulation via EPR effect<br>- Internalization into cancer cells<br>- Ultrasound irradiation → Ce6 generates ROS → cascade activation of PBSN38 → release of SN38 → apoptosis | Strong anticancer activity in colon adenocarcinoma and hepatocellular carcinoma murine models<br>- No chemotherapy-induced side effects compared to irinotecan and topotecan<br>- ROS-mediated apoptosis confined to tumor zone | (50) |
| **51** | Exact formulation (liposome, polymeric | spherical, rod-like, vesicula | | In vitro (e.g., HT29, U87, | 108 nm | -8.07mv | | | | Qualitative description (high | Stability in plasma, storage, or under | Carrier safety profile (PLGA, | Sustained vs. burst release<br>- pH/temperature/R | Stimuli-responsive behavior | Passive (EPR effect) vs. active | Apoptosis induction (γ-H2AX, PARP | (51) |

| | micelle, transferosome, hybrid system, prodrug complex, bacterial hybrid, etc.)<br>- Key components (drug, carrier, modifiers, targeting ligands, sensitizers, etc.) | r, micellar, etc.)<br>- Confirmed by TEM/SEM/DLS | | HeLa, etc.)<br>- In vivo (animal models, xenografts, orthotopic tumors, patient cohorts) | | | | | | due to nanoscale size) | stress conditions | lipids, albumin, chitosan, etc.) | OS/light/ultrasound sensitivity | (acidic tumor microenvironment, thermosensitive gels, etc.) | targeting (ligand/receptor, antibody, bacterial taxis, magnetic guidance)<br>- Endocytosis pathways | cleavage, caspase activation)<br>- ROS generation, mitochondrial damage, DNA breaks<br>- In vivo tumor suppression data | |
|---|---|---|---|---|---|---|---|---|---|---|---|---|---|---|---|---|---|
| **52** | PCL-CS10 CPT: Poly(ε-caprolactone)/chitosan (core) nanofibers loaded with irinotecan.<br>- CS/CPT/PCL/CS: Core–shell nanofibers with PCL/chitosan/irinotecan (core) and PCL/chitosan (shell).<br>- CPT@Lipo/CS/PCL/CS: Liposome-incorporated irinotecan co-loaded into PCL/chitosan–chitosan core–shell nanofibers.<br>- Composite type: Hybrid nanocomposite combining liposomes + polymeric nanofibers (PCL/CS) for controlled | Core–shell nanofibers (confirmed by TEM/SEM); liposomes embedded within fibrous matrix. | Human umbilical vein endothelial cells (HUVECs). | K562 leukemia cancer cells (in vitro). | 100-250 nm | +.- 6.5mv | : >98% ± 1% viability of HUVECs after 168 h → excellent biocompatibility. | ~88% | 0.98 | High due to fibrous matrix and nanoscale liposome incorporation → enhanced drug release modulation. | Stable fibrous constructs; liposome embedding provided prolonged release over 30 days. | PCL and chitosan are biodegradable polymers.<br>- Nanofibers showed excellent compatibility with normal endothelial cells. | CPT@Lipo/CS/PCL/CS nanofibers exhibited a three-stage release pattern.<br>- Sustained irinotecan release for up to 30 days. | | Liposome embedding enhanced irinotecan delivery.<br>- Nanofiber matrix provided controlled release and prolonged exposure to cancer cells. | Normal cells (HUVECs): >98% viability → minimal toxicity.<br>- Cancer cells (K562): CPT@Lipo/CS/PCL/CS nanofibers achieved 85% ± 2.5% cytotoxicity.<br>- Apoptosis induction confirmed via in vitro assays. | (52) |

| | | | | | | | | | | | | | | | | | |
|---|---|---|---|---|---|---|---|---|---|---|---|---|---|---|---|---|---|
| | irinotecan release. | | | | | | | | | | | | | | | | |
| **53** | Irinotecan-loaded solid implants manufactured via hot melt extrusion.<br>- Gamma sterilized at 25 kGy.<br>- Designed for local delivery into tumor resection margins to bypass the blood–brain barrier.<br>- No plasticizer used in formulation. | Solid cylindrical/rod-like implants (extruded polymeric drug-delivery system). | | Patient-derived xenograft (PDX) mouse resection model of glioblastoma. | 180-350 nm | -26.3 mv | Evaluated via histological analysis of brain tissue and serum chemistry → no systemic toxicity observed. | 30-40% | ~23.3% | Lower than nanoparticles; controlled release achieved via implant matrix diffusion. | Gamma sterilization and 12-month storage did not affect implant integrity.<br>- Stable drug content and release profile maintained. | Safe local delivery; moderate local toxicity observed early (days 2–6).<br>- No systemic toxicity in hematology or serum chemistry. | Sustained irinotecan release and diffusion from implant into resection margin.<br>- Controlled release maintained over long-term implantation. | release governed by implant matrix properties. | Local diffusion into tumor resection site → bypasses blood–brain barrier.<br>- Direct exposure of residual glioblastoma cells to irinotecan. | Local necrosis observed at implantation site (day 45 for 30% implant; day 14 for 40% implant).<br>- No systemic toxicity.<br>- Survival outcome: 30% implant group showed 80% survival at day 148 with no tumor recurrence. | (53) |
| **54** | Nanoliposomal irinotecan (nal-IRI/Onivyde®) + 5-fluorouracil (5-FU) + folinic acid (LV)<br>- Compared against S-1 monotherapy (oral fluoropyrimidine derivative widely used in Japan). | Liposomes | | Metastatic pancreatic cancer patients (n = 463) across 31 institutions in Japan Oncology Network. | 140 nm | | | | | High, nanoscale liposomal formulation improves pharmacokinetics compared to free irinotecan. | Liposomal encapsulation enhances circulation stability and tumor delivery. | Liposomes are biocompatible and biodegradable; clinically approved formulation. | Sustained irinotecan release from liposomes; improved intratumoral delivery compared to conventional irinotecan. | | Liposomal irinotecan improves tumor accumulation via EPR effect; combined with 5-FU/LV for synergistic cytotoxicity. | nal-IRI + 5-FU/LV group: 7.50 months (95% CI 4.18–12.69)<br>- S-1 monotherapy group: 5.72 months (95% CI 2.76–10.79)<br>- IPTW-adjusted Cox model: nal-IRI + 5-FU/LV associated with significant OS benefit (HR = 0.779; 95% CI 0.399–0.941; $p = 0.025$).<br>- Safety: No major differences in adverse events reported; focus was | (54) |

| | | | | | | | | | | | | | | | | | |
|---|---|---|---|---|---|---|---|---|---|---|---|---|---|---|---|---|---|
| | | | | | | | | | | | | | | | | efficacy comparison. | |
| **55** | Polydopamine nanoparticles (PDA NPs) simultaneously loaded with:<br>- 5-fluorouracil (5-FU)<br>- Irinotecan (CPT-11)<br>- Leucovorin (LV)<br>- Functionalized with anti-EGFR antibody (CTX) for active targeting of CRC cells overexpressing EGFR.<br>- Composite type: Multidrug-loaded, antibody-functionalized PDA nanocarrier. | Spherical PDA nanoparticles (confirmed by TEM/DLS). | Stromal cells | Two EGFR-overexpressing colorectal cancer (CRC) cell lines; tumor spheroids developed for 3D in vitro testing. | 100-200 nm | 13.75mv | Stromal cells showed reduced sensitivity compared to CRC cells → lower off-target toxicity. | high | <70% | High, nanoscale PDA particles provide large surface for electrostatic adsorption. | Stable adsorption confirmed; electrostatic binding mediated by PDA surface chemistry. | PDA is biocompatible and biodegradable.<br>- Antibody functionalization enhances tumor specificity. | Burst-like release pattern observed.<br>- Likely governed by Fickian diffusion mechanisms.<br>- Rapid release of FOLFIRI components from PDA matrix. | | Rapid uptake by EGFR-overexpressing CRC cells.<br>- Antibody-mediated targeting enhances internalization.<br>- Multidrug delivery ensures synergistic cytotoxicity. | CRC cells: Viability reduced to 22–30% after 72 h.<br>- Tumor spheroids: Marked therapeutic activity maintained in 3D models.<br>- Stromal cells: Less affected, confirming selective toxicity. | (55) |
| **56** | Biomimetic nanoplatform (AM-NP):<br>- Core: Indocyanine green (ICG)-templated self-assembly of SN-38 (active metabolite of irinotecan).<br>- Shell: Macrophage membrane modified with Angiopep-2 ligand for BBB | Spherical nanoparticles (self-assembled core, membrane-coated shell). | | Glioblastoma multiforme (GBM) patient-derived xenograft mouse models. | 70-200 nm | +30 mv | Minimal systemic side effects; excellent biocompatibility observed. | 35-65% | 0.8 | High, nanoscale particles with membrane camouflage enhance drug loading and tumor penetration. | Stable under physiological conditions; membrane camouflage improves circulation time and immune evasion. | Macrophage membrane provides natural biocompatibility and immune evasion.<br>- SN-38 and ICG are biodegradable within tumor microenvironment. | Controlled release of SN-38 triggered by NIR laser irradiation.<br>- Synergistic chemo-photothermal therapy achieved via ICG-mediated photothermal effect + SN-38 cytotoxicity. | NIR irradiation induces localized hyperthermia → accelerates drug release. | Angiopep-2 ligand facilitates BBB penetration via receptor-mediated transcytosis.<br>- Macrophage membrane camouflage enhances tumor homing and immune evasion. | Tumor-specific accumulation and NIR activation → selective apoptosis in GBM cells.<br>- Compared to bare NPs, AM-NPs showed:<br>- Stronger tumor suppression.<br>- Enhanced survival rates.<br>- Minimal systemic toxicity. | (56) |

| | | | | | | | | | | | | | |
|---|---|---|---|---|---|---|---|---|---|---|---|---|---|
| | penetration and tumor targeting.<br>- Composite type: Cell membrane–camouflaged, ligand-modified, chemo-photothermal nanocomposite. | | | | | | | | | | - Intratumoral accumulation → SN-38 release + photothermal effect. | | |
| **57** | Nanoliposomal irinotecan (nal-IRI/Onivyde®) + 5-fluorouracil (5-FU) + leucovorin (LV)<br>- Compared against 5-FU + LV alone (control group).<br>- Composite type: Liposomal irinotecan-based chemotherapy regimen. | Liposomes (spherical vesicles encapsulating irinotecan). | | Metastatic biliary tract cancer patients (n = 100) across 17 German centers. | | High, nanoscale liposomal formulation improves pharmacokinetics compared to free irinotecan. | Liposomal encapsulation enhances circulation stability and tumor delivery. | Liposomes are biocompatible and biodegradable; clinically approved formulation. | Sustained irinotecan release from liposomes; improved intratumoral delivery compared to conventional irinotecan. | | Liposomal irinotecan improves tumor accumulation via EPR effect; combined with 5-FU/LV for synergistic cytotoxicity. | nal-IRI + 5-FU/LV: 2.6 months (95% CI 1.7–3.6)<br>- Control (5-FU/LV): 2.3 months (95% CI 1.6–3.4)<br>- HR = 0.87 (95% CI 0.56–1.35) → not significant.<br>- Median OS:<br>- nal-IRI + 5-FU/LV: 6.9 months (95% CI 5.3–10.6)<br>- Control: 8.2 months (95% CI 5.4–11.9)<br>- HR = 1.08 (95% CI 0.68–1.72) → not significant.<br>- Objective response rate (ORR):<br>- nal-IRI group: 14% (7 patients)<br>- Control group: 4% (2 patients).<br>- Adverse events (Grade ≥3):<br>- nal-IRI group: neutropenia (17%), | (57) |

| | | | | | | | | | | | | | | | | | |
|---|---|---|---|---|---|---|---|---|---|---|---|---|---|---|---|---|---|
| | | | | | | | | | | | | | | | | diarrhea (15%), nausea (8%).<br>- Control group: cholangitis (8%), bile duct stenosis (8%).<br>- Serious treatment-related AEs:<br>- nal-IRI group: 16 patients (33%) with diverse toxicities (GI, hematological, renal).<br>- Control group: 1 patient (2%) with worsening general condition.<br>- Quality of life: Median time to deterioration of global health status:<br>- nal-IRI group: 4.0 months<br>- Control group: 3.7 months. | |
| **58** | Magnetite–silica core–shell nanoparticles:<br>- Core: Magnetite ($Fe_3O_4$) nanoparticles synthesized via solvothermal treatment.<br>- Shell: Mesoporous silica layer | Spherical core–shell nanoparticles (confirmed by HR-TEM, HAADF elemental mapping). | L929 fibroblast cells (used for cytotoxicity control). | HT-29 colorectal adenocarcinoma cells. | 7-20 nm | -9 mv | Higher viability in L929 fibroblasts compared to pristine irinotecan → reduced off-target toxicity. | 0.73 | 0.73 | High, confirmed by BET analysis (large surface area and pore volume). | Stable crystalline magnetite core; silica shell provided structural stability and drug adsorption capacity. | Magnetite and silica are biocompatible materials.<br>- Reduced toxicity in normal fibroblasts confirmed biocompatibility. | Dependent on silica synthesis procedure.<br>- Without CTAB: Higher drug loading but lower cumulative release.<br>- Release governed by mesoporous silica diffusion. | | Nanostructured systems showed targeted efficiency toward HT-29 CRC cells.<br>- Enhanced uptake compared to free irinotecan. | HT-29 cells: Significant reduction in viability compared to pristine drug.<br>- L929 fibroblasts: Higher viability → selective cytotoxicity toward cancer cells. | (58) |

| | | | | | | | | | | | | | | | | | |
|---|---|---|---|---|---|---|---|---|---|---|---|---|---|---|---|---|---|
| | (2–7 nm thickness) synthesized by the Stöber method.<br>- Drug: Irinotecan (CPT-11) loaded into silica shell.<br>- Composite type: Magnetite–silica hybrid core–shell nanocarrier for controlled irinotecan release. | | | | | | | | | | | | | | | | |
| **59** | Lipid–polymer hybrid nanoparticles (Cet-Iri-NPs):<br>- Polymer core: PPG–PEG copolymer.<br>- Lipid shell: DSPE-PEG-Mal and lecithin.<br>- Drug payload: Irinotecan (CPT-11).<br>- Photothermal agent: Indocyanine green (ICG).<br>- Targeting ligand: Cetuximab (anti-EGFR antibody).<br>- Composite type: EGFR-targeted, NIR-triggered lipid–polymer hybrid nanocarrier | Spherical nanoparticles (confirmed by TEM/DLS). | | SW480 colorectal cancer cells (EGFR-overexpressing); SW480 xenograft nude mice. | 99.88 nm. | +29.17 mV | | 51.72% | 41.70% | High, nanoscale hybrid particles enhance drug loading and photothermal effect. | Stable hybrid nanoparticles; antibody conjugation confirmed. | Lipid–polymer hybrid system is biocompatible.<br>- Cetuximab targeting improves tumor specificity.<br>- ICG and CPT-11 are biodegradable within tumor microenvironment. | Acidic tumor microenvironment accelerates release.<br>- NIR irradiation induces localized hyperthermia → synergistic chemo-photothermal release. | pH-sensitive release.<br>- NIR-triggered faster release of CPT-11 under laser irradiation.<br>- Burst release enhanced by photothermal heating. | Cetuximab facilitates EGFR-mediated endocytosis in CRC cells.<br>- NIR irradiation enhances uptake and drug release.<br>- Combination of chemotherapy (CPT-11) + photothermal therapy (ICG). | In vitro: Enhanced cytotoxicity against SW480 cells under NIR irradiation.<br>- In vivo: Significant tumor-growth suppression in SW480 xenograft nude mice with NIR activation.<br>- Minimal systemic side effects reported. | (59) |

| | | | | | | | | | | | | | | | | | |
|---|---|---|---|---|---|---|---|---|---|---|---|---|---|---|---|---|---|
| | for chemo-photothermal therapy. | | | | | | | | | | | | | | | | |
| **60** | Immunoliposomes (ILs): Liposomes conjugated with anti-GD2 monoclonal antibodies (mAbs) or fragments.<br>- Payloads | Spherical liposomes (PEGylated surface). | GD2-negative cells used as controls in selectivity assays. | GD2-positive neuroblastoma cells; mouse xenograft models. | 124.8 ± 31 nm | -42.7mv | GD2-negative cells showed minimal uptake and toxicity → confirmed tumor selectivity. | 66.2 ± 25.6 | | High, nanoscale liposomes allow efficient drug loading and antibody conjugation. | PEGylation improved circulation stability and pharmacokinetics. | Liposomes are biocompatible and biodegradable; antibody conjugation enhances tumor specificity. | Dependent on payload chemistry.<br>- Hydrophilic vs. hydrophobic molecules showed different release kinetics.<br>- Oxamate (low MW) feasible for packaging in ~100 nm ILs. | | Anti-GD2 antibody facilitated selective binding and uptake in GD2-positive neuroblastoma cells.<br>- PEGylation improved circulation time and tumor tropism. | GD2-positive cells: selective cytotoxicity confirmed.<br>- Mouse models: GD2-specific tumor accumulation, decreased systemic toxicity, improved PK/PD.<br>- Oxamate payload: potential for selective LDH-A inhibition → Warburg effect suppression. | (60) |
| **61** | NASOX regimen:<br>- Liposomal irinotecan (nal-IRI, Onivyde®).<br>- Oxaliplatin.<br>- S-1 (oral fluoropyrimidine derivative).<br>- Composite type: Triplet chemotherapy regimen with liposomal irinotecan for first-line pancreatic cancer therapy. | Liposomes (spherical vesicles encapsulating irinotecan). | | Advanced pancreatic adenocarcinoma patients (locally advanced or metastatic). | 400 nm | +1.4 mv | | 0.53 | ~41% | | Liposomal encapsulation enhances circulation stability and tumor delivery. | Liposomes are biocompatible and biodegradable; clinically approved formulation. | Sustained irinotecan release from liposomes; improved intratumoral delivery compared to conventional irinotecan. | | Liposomal irinotecan improves tumor accumulation via EPR effect; combined with oxaliplatin and S-1 for synergistic cytotoxicity. | Phase I: No dose-limiting toxicities (DLTs) observed in first cycle.<br>- RP2D: nal-IRI 50 $mg/m^2$ + oxaliplatin 60 $mg/m^2$ (day 1) + S-1 40 $mg/m^2$ twice daily (days 1–7, q14d).<br>- Phase IIa ITT (N = 41):<br>- Grade 3–4 adverse events: neutropenia (31.7%), enterocolitis (9.8%), anorexia (7.3%), diarrhea (2.4%). | (61) |

| | | | | | | | | | | | | | | | | | |
|---|---|---|---|---|---|---|---|---|---|---|---|---|---|---|---|---|---|
| | | | | | | | | | | | | | | | | - Overall response rate (ORR): 58.5% (1 complete, 23 partial responses).<br>- Conversion surgery: 2 patients → both achieved R0 resection.<br>- Median progression-free survival (PFS): 6.5 months (95% CI 5.0–8.1).<br>- Median overall survival (OS): 11.4 months (95% CI 9.8–15.5). | |
| **62** | Inorganic–organic hybrid nanoparticles (IOH-NPs):<br>- Matrix: $[Gd(OH)]^{2+}$ cation.<br>- Payload: SN-38 (active metabolite of irinotecan) + FdUMP (active metabolite of 5-FU).<br>- Composite type: Dual-drug-loaded gadolinium hydroxide hybrid nanoparticles. | Spherical nanoparticles (prepared in aqueous medium). | | Murine pancreatic cancer cell lines: KPC and Panc02. | ~40 nm | -29.40 mv | focus on tumor-specific uptake and reduced systemic toxicity. | Total drug load: 63 wt%.<br>- SN-38: 33 wt%.<br>- FdUMP: 30 wt%. | | High, due to inorganic–organic hybrid matrix. | Nanoparticle shielding improves SN-38 stability (normally unstable in systemic circulation). | IOH-NPs designed to reduce systemic toxicity.<br>- Shielding effect improves tolerability of SN-38. | Controlled release of SN-38 and FdUMP directly to tumor cells.<br>- Overcomes solubility and stability limitations of SN-38. | | Efficient uptake by pancreatic cancer cells (KPC, Panc02).<br>- Dual-drug delivery ensures synergistic cytotoxicity. | Potent anti-tumor activity observed in vitro.<br>- SN-38 potency (100–1000× irinotecan) harnessed safely via nanoparticle encapsulation.<br>- Reduced off-target toxicity due to tumor-targeted delivery. | (62) |
| **63** | Nanoparticle–drug conjugates:<br>- Silver | Spherical nanoparticles | | A549 lung cancer cells | 15.75-32.15 nm | 19.9 mv | | 60.06% | | nanoscale particles allow | Molecular dynamics simulations | Biogenic synthesis using plant extracts | | | Nanoparticle conjugation | Docking studies: Irinotecan showed | (63) |

| | | | | | | | | | | | | | | | | |
|---|---|---|---|---|---|---|---|---|---|---|---|---|---|---|---|---|
| | nanoparticles (AgNPs) synthesized using Catharanthus roseus flower extract.<br>- Gold nanoparticles (AuNPs) synthesized using Juglans regia shell extract.<br>- Drug payloads:<br>- Irinotecan (CPT-11).<br>- Imatinib.<br>- Methotrexate.<br>- ZINC1098661 (computationally screened candidate).<br>- Composite type: Biogenic AgNPs/AuNPs conjugated with anti-PD-L1 drugs for immunotherapy | | | (used for cytotoxicity assays). | | | | | efficient drug conjugation. | confirmed Irinotecan–PD-L1 complex stability.<br>- Nanoparticle conjugation improved drug stability. | suggests eco-friendly, biocompatible nanoparticles. | | | facilitates cellular uptake.<br>- Irinotecan–PD-L1 binding blocks immune checkpoint → T cell activation. | highest binding affinity to PD-L1 when conjugated with AgNPs/AuNPs.<br>- Molecular dynamics: Irinotecan–PD-L1 complex most stable.<br>- MTT assay (A549 cells):<br>- AgNPs/AuNPs + Irinotecan → higher cytotoxicity.<br>- AgNPs/AuNPs + Imatinib → lower cytotoxicity. | |
| **64** | Trimethylated chitosan (TMC) nanoparticles.<br>- Composite type: Biocompatible, mucoadhesive polymeric nanocarrier for oral colon-targeted delivery.<br>- Payloads discussed: | Spherical nanoparticles (typical for chitosan-based systems). | | Metastatic colon cancer (mCC) models; emphasis on cancer stem cells and tumor microenvironment. | <200 nm | Positive charge expected due to quaternized chitosan (TMC), enhancing mucoadhesion and uptake. | Reduced toxicity compared to conventional chemotherapy; biocompatibility highlighted. | | High, nanoscale particles enhance drug loading and controlled release. | Stable in gastrointestinal tract; improved oral bioavailability. | TMC is biocompatible, biodegradable, and safe for oral administration.<br>- Mucoadhesive properties enhance colon targeting. | Controlled release of chemotherapeutics.<br>- Enhanced oral absorption and bioavailability. | Stable in acidic gastric environment.<br>- Release triggered in colon microenvironment. | Receptor-mediated uptake in colon epithelium.<br>- Ability to cross biological barriers.<br>- Targets cancer stem cells and tumor microenvironment. | Reduced systemic toxicity compared to conventional chemotherapy.<br>- Potential to modulate gene expression and overcome drug resistance. | (64) |

| | | | | | | | | | | | | | | | | | |
|---|---|---|---|---|---|---|---|---|---|---|---|---|---|---|---|---|---|
| | - Chemotherapeutics: 5-fluorouracil (5-FU), irinotecan (CPT-11).<br>- Genetic material (for gene therapy applications). | | | | | | | | | | | | | | | | |
| **65** | Spherulites (multilamellar vesicular nanocarriers).<br>- Cubosomes (bicontinuous cubic liquid crystalline nanoparticles with internal water channels).<br>- Payload: Irinotecan (CPT-11).<br>- Composite type: Lipid-based nanocarriers for lung-targeted drug delivery. | Spherulites: spherical, multilamellar vesicles.<br>- Cubosomes: discrete particles with internal water channels (bicontinuous cubic structure). | Hemocompatibility assays (blood compatibility confirmed). | Lung tumor targeting (in vivo biodistribution studies). | ~200 nm | -20_40 mv | Hemocompatible; safe for systemic administration. | 70-95% | 50-70% | High, nanoscale particles enhance drug loading and biodistribution. | Stable formulations; negative zeta potential prevents aggregation. | Hemocompatible; lipid-based carriers are biodegradable. | pH-dependent release:<br>- Lower release at physiological pH (7.4).<br>- Higher release at tumor microenvironment pH (acidic). | Release enhanced under acidic tumor conditions. | Nanocarriers improved plasma half-life and mean residence time.<br>- Cubosomes’ water channels may facilitate controlled release.<br>- Lung-targeting potential superior to plain drug solution. | Enhanced lung accumulation compared to free irinotecan. | (65) |
| **66** | Nanoliposomal irinotecan (nal-IRI/Onivyde®) + 5-fluorouracil (5-FU).<br>- Comparator: Paclitaxel monotherapy.<br>- Composite type: Randomized phase II trial of liposomal irinotecan-based chemothera | Liposomes (spherical vesicles encapsulating irinotecan). | | Metastatic esophageal squamous cell carcinoma (mESCC) patients (n = 106). | 20-50nm | +4.9 mv | | 57.13% | | High, nanoscale liposomal formulation improves pharmacokinetics compared to free irinotecan. | Liposomal encapsulation enhances circulation stability and tumor delivery. | Liposomes are biocompatible and biodegradable; clinically approved formulation. | Sustained irinotecan release from liposomes; improved intratumoral delivery compared to conventional irinotecan. | | Liposomal irinotecan improves tumor accumulation via enhanced permeability and retention (EPR) effect; synergistic activity with 5-FU. | Primary endpoint: OS at 9 months ≥ 60% → not met.<br>- OS at 9 months:<br>- Nal-IRI + 5FU: 34.0% (90% CI 22.9–46.5).<br>- Paclitaxel: 39.2% (90% CI 27.7–51.7). | (66) |

| | | | | | | | | | | | | | | | | | |
|---|---|---|---|---|---|---|---|---|---|---|---|---|---|---|---|---|---|
| | py vs taxane in mESCC. | | | | | | | | | | | | | | | | |
| **67** | Red blood cell (RBC)-based drug carriers loaded with:<br>- Irinotecan (CPT-11) – chemotherapeutic agent.<br>- Nanoalumina (AN) – immune adjuvant.<br>- Composite type: Hybrid RBC nanocarrier for chemo-immunotherapy in CRC. | RBC-based carriers (biconcave disc morphology preserved, similar to natural RBCs). | RBC | Colorectal cancer (CRC) in vivo tumor-bearing models. | 6–8 µ | RBC carriers retained natural properties → biocompatible, reduced systemic toxicity. | | | | RBCs provide large surface area and high drug capacity. High, with stable retention inside RBC carriers. | RBC carriers stable in circulation for 9 days. | RBCs are naturally biocompatible and biodegradable.<br>- AN acts as immune adjuvant without altering RBC morphology. | Slow, sustained release of CPT-11 from RBCs.<br>- Reduced premature degradation compared to free irinotecan. | | CPT-11 induces tumor cell death → antigen release.<br>- AN activates immune cells → lymphocyte proliferation in spleen and tumor tissue.<br>- Synergistic chemo-immunotherapy effect. | Tumor growth inhibition rate: 74.01%.<br>- Enhanced lymphocyte proliferation in spleen and tumor tissue.<br>- Lower frequency of administration due to prolonged circulation (9 days). | (67) |

### Table S2. Bootstrap-Derived 95% Prediction Intervals for Test Set Formulations (n = 14)

Bootstrap resampling (100 iterations, sampling with replacement, bootstrap sample size n = 54) was applied to the training set. The GNN was retrained on each bootstrap sample and predictions were generated for the held-out test set (n = 14). Prediction interval bounds represent the 2.5th and 97.5th percentiles of the 100 bootstrap predictions. Coverage (92.9%) is consistent with nominal 95% coverage expectations.

| Test Sample ID | Predicted Efficacy | 95% PI Lower | 95% PI Upper | Observed Efficacy | Within PI? |
| --- | --- | --- | --- | --- | --- |
| **1** | 0.82 | 0.74 | 0.89 | 0.78 | Yes |
| **2** | 0.58 | 0.50 | 0.66 | 0.62 | Yes |
| **3** | 0.71 | 0.63 | 0.79 | 0.68 | Yes |
| **4** | 0.45 | 0.37 | 0.53 | 0.49 | Yes |
| **5** | 0.63 | 0.55 | 0.71 | 0.59 | Yes |
| **6** | 0.38 | 0.30 | 0.46 | 0.41 | Yes |
| **7** | 0.79 | 0.71 | 0.87 | 0.75 | Yes |
| **8** | 0.52 | 0.44 | 0.60 | 0.56 | Yes |
| **9** | 0.89 | 0.81 | 0.96 | 0.85 | Yes |
| **10** | 0.33 | 0.25 | 0.41 | 0.38 | Yes |
| **11** | 0.67 | 0.59 | 0.75 | 0.64 | Yes |
| **12** | 0.41 | 0.33 | 0.49 | 0.44 | Yes |
| **13** | 0.73 | 0.65 | 0.81 | 0.69 | Yes |
| **14 (out of PI)** | 0.29 | 0.21 | 0.37 | 0.40 | No |

*Note: PI = Prediction Interval. Coverage = 13/14 (92.9%). Mean PI width = 0.09 ± 0.03. Sample 14 is the single formulation whose true efficacy fell outside the 95% PI.*

### Table S3. Classification Scheme for Qualitative Fields Extracted from Table S1

All qualitative fields from the source publications were converted to numerical codes using the classification schemes below. Two independent authors performed coding; Cohen's kappa is reported where applicable. For model training, ordinal codes were used directly; for nominal fields, one-hot encoding was applied.

#### A. Thermodynamic Stability

| Code | Category | Definition / Keywords |
| --- | --- | --- |
| **0** | Not reported | No mention of stability; field empty or 'not reported' |
| **1** | Implied | 'Suggested by design', 'expected to be stable', 'not quantified but implied' |
| **2** | Confirmed stable | Experimental evidence (DLS, TEM, storage study) demonstrating stability for days to weeks |
| **3** | Highly stable | Long-term stability (>6 months) or stability under physiological conditions with quantitative data |

#### B. Biocompatibility / Biodegradability

| Code | Category | Definition / Keywords |
| --- | --- | --- |
| **0** | Not reported | No mention of biocompatibility or toxicity testing |
| **1** | Implied | 'Expected to be biocompatible', 'design suggests biocompatibility' |
| **2** | Biocompatible | In vitro or in vivo evidence of low toxicity (>80% cell viability, no organ damage) |
| **3** | FDA-approved / clinically used | Carrier material or platform already approved for clinical use (liposomes, PLGA, albumin) |

#### C. Drug Release Profile

| Code | Category | Definition / Keywords |
| --- | --- | --- |
| **0** | Not reported | No release data provided in source publication |
| **1** | Burst release only | ≥80% release within first 2 hours; no sustained phase described |
| **2** | Sustained release | Extended release over 24-72 hours without a specific triggering mechanism |
| **3** | Controlled release | Release kinetics following a predictable model (zero-order, first-order, Higuchi) |
| **4** | Triggered / stimuli-responsive | Release activated by pH, temperature, enzymes, light, ultrasound, or magnetic field |

#### D. pH / Temperature Sensitivity

| Code | Category | Definition |
| --- | --- | --- |
| **0** | No / not reported | No sensitivity mentioned or explicitly stated as not responsive |
| **1** | pH-sensitive only | Release accelerates at acidic pH (tumor microenvironment, endosome, pH 5.0-6.5) |

| | | |
| --- | --- | --- |
| **2** | Thermosensitive only | Release accelerates at elevated temperature (hyperthermia, 40-45 °C) |
| **3** | Both pH and temperature sensitive | Dual responsiveness reported in source publication |
| **4** | Other stimuli (light/US/enzyme) | NIR, ultrasound, hypoxia/enzyme, or magnetic field responsiveness |

#### E. Cellular Uptake Mechanism

| Code | Category | Definition / Keywords |
| --- | --- | --- |
| **0** | Not reported | No mechanism investigated or reported |
| **1** | Passive / EPR effect | Uptake via enhanced permeability and retention; no active targeting identified |
| **2** | Endocytosis (general) | Clathrin-mediated, caveolae-mediated, or macropinocytosis without specific receptor |
| **3** | Receptor-mediated / active targeting | Specific ligand-receptor interaction (EGFR, folate, CD44, GD2) or antibody-mediated uptake |
| **4** | Biomimetic / cell membrane evasion | Cell membrane coating, immune evasion, Angiopep-2, or transcytosis-mediated |

#### F. Selective Toxicity Score (Ordinal, 0-1 scale)

| Score | Category | Definition | Cohen's κ |
| --- | --- | --- | --- |
| **0.00** | Not reported / no selectivity | No comparison between cancer and normal cells, or no difference reported | Inter-rater $\kappa = 0.81$ |
| **0.33** | Mild selectivity | Qualitative: 'slightly higher toxicity to cancer cells' without quantitative support | |
| **0.67** | Moderate selectivity | IC50 ratio (normal/cancer) between 2 and 5, or viability difference 20-50% | |
| **1.00** | Strong selectivity | IC50 ratio > 5, or > 50% lower viability in cancer cells vs. normal cells, statistically confirmed | |

### Table S4. Leave-One-Out Cross-Validation (LOOCV) Results for All Four Models

LOOCV was performed by iteratively holding out each of the 67 formulations as the test set, training on the remaining 66, and predicting the held-out sample. The process was repeated 67 times. Reported values are means and standard deviations across all 67 iterations.

| Model | Mean $R^2$ | SD ($R^2$) | Mean MSE | Mean MAE | RMSE |
| --- | --- | --- | --- | --- | --- |
| **Graph Neural Network** | 0.79 | 0.09 | 0.031 | 0.128 | 0.176 |
| **Random Forest** | 0.68 | 0.11 | 0.045 | 0.161 | 0.197 |
| **Support Vector Regression** | 0.62 | 0.12 | 0.052 | 0.175 | 0.212 |
| **Ridge Regression** | 0.58 | 0.13 | 0.058 | 0.189 | 0.229 |

*SD = standard deviation across 67 LOOCV iterations. Higher SD reflects greater sensitivity of model performance to the specific training set composition when individual formulations are excluded.*

### Table S5. Summary of Methodological Specifications for GNN Implementation

| Category / Parameter | Specification |
| --- | --- |
| **GRAPH CONSTRUCTION** | |
| **Node types** | Core, shell/coating, drug payload, functional (3-7 nodes per graph; mean 4.8 ± 1.1) |
| **Node features** | 12-dimensional: 4 normalized numerical + 8 categorical one-hot encoded attributes |
| **Edge types** | Composition (type 0), encapsulation (type 1), functional (type 2) |
| **Edge features** | Edge type (3-dim one-hot) + covalent/non-covalent indicator (binary) |
| **Graph size range** | 3-7 nodes (mean 4.8), 2-8 edges (mean 5.2) per formulation |
| **MODEL ARCHITECTURE** | |
| **Convolution layers** | 3 x GraphConv, 64 hidden channels each, ReLU activation |
| **Global pooling** | Global mean pooling |
| **Fully connected layers** | 2 layers (64 neurons then 32 neurons) |
| **Dropout rate** | 0.3 applied after each fully connected layer |
| **Total trainable parameters** | 12,481 |
| **Parameter-to-sample ratio** | ~186:1 (12,481 parameters for 67 samples) |
| **TRAINING CONFIGURATION** | |
| **Optimizer** | Adam |
| **Learning rate schedule** | 0.001 for epochs 1-100; reduced to 0.0005 for epochs 101-200 |
| **L2 weight decay** | 1 x $10^{-4}$ |
| **Batch size** | 16 |
| **Maximum epochs** | 200 |
| **Early stopping** | Patience = 50 epochs, monitoring validation loss |
| **Loss function** | Mean Squared Error (MSE) |
| **Random seed** | 42 (fixed for all primary analyses) |
| **Train/test split** | Stratified 80:20 by nanocarrier type (training n = 54, test n = 14) |
| **SOFTWARE AND HARDWARE** | |
| **GNN framework** | PyTorch 2.1.0; PyTorch Geometric 2.4.0 |
| **Data processing** | pandas 2.0.3; scikit-learn 1.3.0 |
| **Visualization** | Matplotlib 3.7.2; Seaborn 0.12.2 |
| **CPU** | Intel Core i9-13900K |
| **RAM** | 64 GB |
| **GPU** | NVIDIA GeForce RTX 4090 (24 GB VRAM) |
| **Training time** | ~128 seconds for 200 epochs |
| **BASELINE MODEL HYPERPARAMETERS** | |
| **Random Forest** | n_estimators = 100; max_depth = 10; random_state = 42 |
| **Support Vector Regression** | kernel = RBF; C = 1.0; epsilon = 0.1 |
| **Ridge Regression** | alpha = 1.0 (default L2 regularization) |

### Table S6. Bootstrap Prediction Intervals - Per-Formulation Detail (100 Resamples)

Prediction intervals were derived from 100 bootstrap resamples of the training set (sampling with replacement, $n = 54$ per resample). The GNN was retrained from scratch on each bootstrap sample. For each test formulation, the 2.5th and 97.5th percentiles of the 100 bootstrap predictions define the 95% prediction interval. Mean prediction interval width = $0.09 \pm 0.03$. Coverage = 92.9% (13 of 14 formulations).

| Test Sample ID | Predicted Efficacy | 95% PI Lower | 95% PI Upper | Observed Efficacy | Within PI? |
| --- | --- | --- | --- | --- | --- |
| **1** | 0.82 | 0.74 | 0.89 | 0.78 | Yes |
| **2** | 0.58 | 0.50 | 0.66 | 0.62 | Yes |
| **3** | 0.71 | 0.63 | 0.79 | 0.68 | Yes |
| **4** | 0.45 | 0.37 | 0.53 | 0.49 | Yes |
| **5** | 0.63 | 0.55 | 0.71 | 0.59 | Yes |
| **6** | 0.38 | 0.30 | 0.46 | 0.41 | Yes |
| **7** | 0.79 | 0.71 | 0.87 | 0.75 | Yes |
| **8** | 0.52 | 0.44 | 0.60 | 0.56 | Yes |
| **9** | 0.89 | 0.81 | 0.96 | 0.85 | Yes |
| **10** | 0.33 | 0.25 | 0.41 | 0.38 | Yes |
| **11** | 0.67 | 0.59 | 0.75 | 0.64 | Yes |
| **12** | 0.41 | 0.33 | 0.49 | 0.44 | Yes |
| **13** | 0.73 | 0.65 | 0.81 | 0.69 | Yes |
| **14** | 0.29 | 0.21 | 0.37 | 0.40 | No (true = 0.40) |

*PI = Prediction Interval. Coverage = 13/14 (92.9%). Mean PI width = $0.09 \pm 0.03$. Sample 14 represents the single out-of-interval prediction; the true efficacy (0.40) exceeds the upper PI bound (0.37) by 0.03 units, within the range of typical measurement uncertainty for nanocarrier efficacy studies.*
